# Ants exhibit flexible sensorimotor control during trail tracking

**DOI:** 10.64898/2026.12.21.775629

**Authors:** Kevin S. Chen, Irina Korshok, Pantong Yao, Boris I. Shraiman, Venkatesh N. Murthy, Siddharth Jayakumar

**Affiliations:** Department of Molecular, Cellular, and Developmental Biology, Yale University, New Haven, CT 06511, USA; Quantitative Biology Institute, Yale University, New Haven, CT 06511, USA; Biological Physics Theory Unit, OIST Graduate University, Okinawa 904-0495, Japan; Department of Physics, University of California San Diego, La Jolla, CA 92093, USA; Department of Physics, University of California, Santa Barbara, CA 93106, USA; Kavli Institute for Theoretical Physics, University of California, Santa Barbara, CA 93106, USA; Center for Brain Science and Department of Molecular & Cellular Biology, Harvard University, Cambridge, MA 02138 USA

## Abstract

Animals navigate complex sensory landscapes, often using diverse sensory inputs to guide efficient, directed movement. Such movement unfolds over a wide range of spatial and temporal scales, yet sensory information is often acquired through brief, local encounters. How animals use this information to adjust sensory sampling in concert with locomotion remains poorly understood. Here, we develop a framework to study this sensorimotor problem using ants tracking pheromonal trails. Using automated tracking as ants follow trails with controlled geometric features, we measure whole-body posture as well as trail-antennal contact. Contacts with the trail are accompanied by pronounced changes in speed together with variable changes in antennal configuration. Despite the apparent complexity of movement, six principal components explain approximately 91.5% of postural variance and reconstruct individual postures with submillimeter accuracy. Importantly, these components are not simply interchangeable descriptions of posture – distinct dimensions are preferentially associated with antennal angle and speed, while their transient relationship with trail contact is comparatively weak. Manipulating features of the trail such as continuity, width, curvature, and gap structure resulted in differential recruitment of these behavioral dimensions. Trail width modulation, for example, strongly shifts antennal configuration without a detectable change in speed, whereas other perturbations of trail geometry alter both variables. Empirical analyses and simulations suggest that diverse tracking behaviors can arise from shared sensorimotor transformations. Rather than expressing a stereotyped response to altered tracking demands, ants exhibit different combinations of locomotion and antennal adjustments across trail geometries. Our results link low-dimensional posture dynamics to active sensing and navigation, thereby providing a framework to identify control principles for naturalistic behavior.

## Introduction

Navigation requires animals to transform relevant sensory information into coordinated movement. This transformation is particularly challenging when sensory information is spatially restricted, intermittent, or acquired through the animal’s own movements (Cardé, 2021; Kleinfeld et al., 2006; Reddy et al., 2022a). In such settings, navigation depends not only on responding to sensory information but also on controlling the movements through which that information is acquired. The path an animal takes, for example, is only one expression of a continuous interaction between sensing and movement. Similar trajectories may arise from different patterns of sensory sampling and locomotion. A central challenge is therefore to identify the behavioral variables that link sensory acquisition to coordinated movement and ultimately to navigation (Reddy et al., 2022b).

Animal movement is inherently high-dimensional, requiring the coordination of body position, appendages, and sensory organs (Brown and de Bivort, 2018; Pereira et al., 2020; Wiltschko et al., 2020). Yet behavioral repertoires often exhibit considerable structure. A relatively small number of postural dimensions can capture much of the variation in movement, as demonstrated in worms and flies (Berman et al., 2014; Stephens et al., 2008). Such compact descriptions offer a powerful means of quantifying behavior, but low dimensionality alone does not establish how movement is controlled. To what extent does the structure of these movements reflect the different demands of sensory sampling and locomotion during navigation?

Trail tracking provides a unique but tractable setting in which to address this question. Ants, for example, have to extract a continuous representation of the trail from discontinuous contacts with spatially restricted chemical signals using their antennae as actively controlled sensory organs while coordinating antennal sampling with body orientation and locomotion (Morgan, 2009). Ants have an exquisite chemical sense which they use for social communication as well as for locating food (Greene and Gordon, 2003; Hölldobler and Wilson, 1990; Steck et al., 2011). Previous studies have characterized distinct antennal sampling strategies during trail following, as well as the relationships between pheromone encounters, steering, and locomotor kinematics (Draft et al., 2018; Hangartner, 1967; Perna et al., 2012; Zollikofer, 1994). Studies of walking fruit flies further show that navigation depends on the timing of odor encounters and the direction of odor motion, demonstrating how spatiotemporal features of chemical signals can guide movement (Demir et al., 2020; Kadakia et al., 2022). Trail geometry can itself influence navigational behavior, and theoretical work suggests that animals may exploit spatial relationships between successive sensory encounters to guide tracking (Jackson et al., 2004; Reddy et al., 2022b). The ability to control and manipulate trail geometry provides an experimental handle on the varying demands of sensory acquisition. What remains less understood is how antennal sampling and whole-body movement are coordinated during navigation as the demands of sensory acquisition change. Do changes in trail geometry elicit concerted adjustments in antennal sampling and locomotion, or can these two components be modulated independently? Furthermore, to what extent can the diversity of tracking behavior arise from shared sensorimotor transformations?

Here, we combine automated tracking of the body, legs, and antennae with experimentally controlled pheromone trails to investigate sensorimotor transformations in the Argentine ant, *Linepithema humile* (Mayr). Originally native to South America, these ants have spread far and wide, displacing native ants (Tsutsui et al., 2000; Wetterer et al., 2009). Argentine ants use their trail pheromone to massively recruit nestmates providing competitive advantage (Cavill et al., 1980, 1979; Choe et al., 2012; Goss et al., 1989). Trail tracking ants are particularly informative because the sensory signal is spatially defined, its acquisition depends on antennal movement, and its geometry can be systematically manipulated. Furthermore, antennal kinematics during walking have been well characterized in the Argentine ant (Clifton et al., 2020a, 2020b). These features allow us to examine how sensory sampling and locomotion are coordinated, and whether their relationship changes with the demands imposed by the sensory environment.

## Results

### Trail contact is accompanied by distinct locomotor and antennal dynamics

We first developed a framework for measuring whole-body posture while ants tracked an olfactory trail. Individual keypoints on the body and antennae were tracked during movement (Mathis et al., 2018), allowing the position of the head and antennae to be related directly to the geometry of the trail (Fig. 1a-c). From these measurements, we extracted speed of the animal, antennal angle, and contacts of the left and right antennae with the trail (Fig. 1d). These variables fluctuated substantially within individual bouts of trail contact, indicating that trail following is not characterized by a single stereotyped posture or locomotor state.

**Figure 1.**
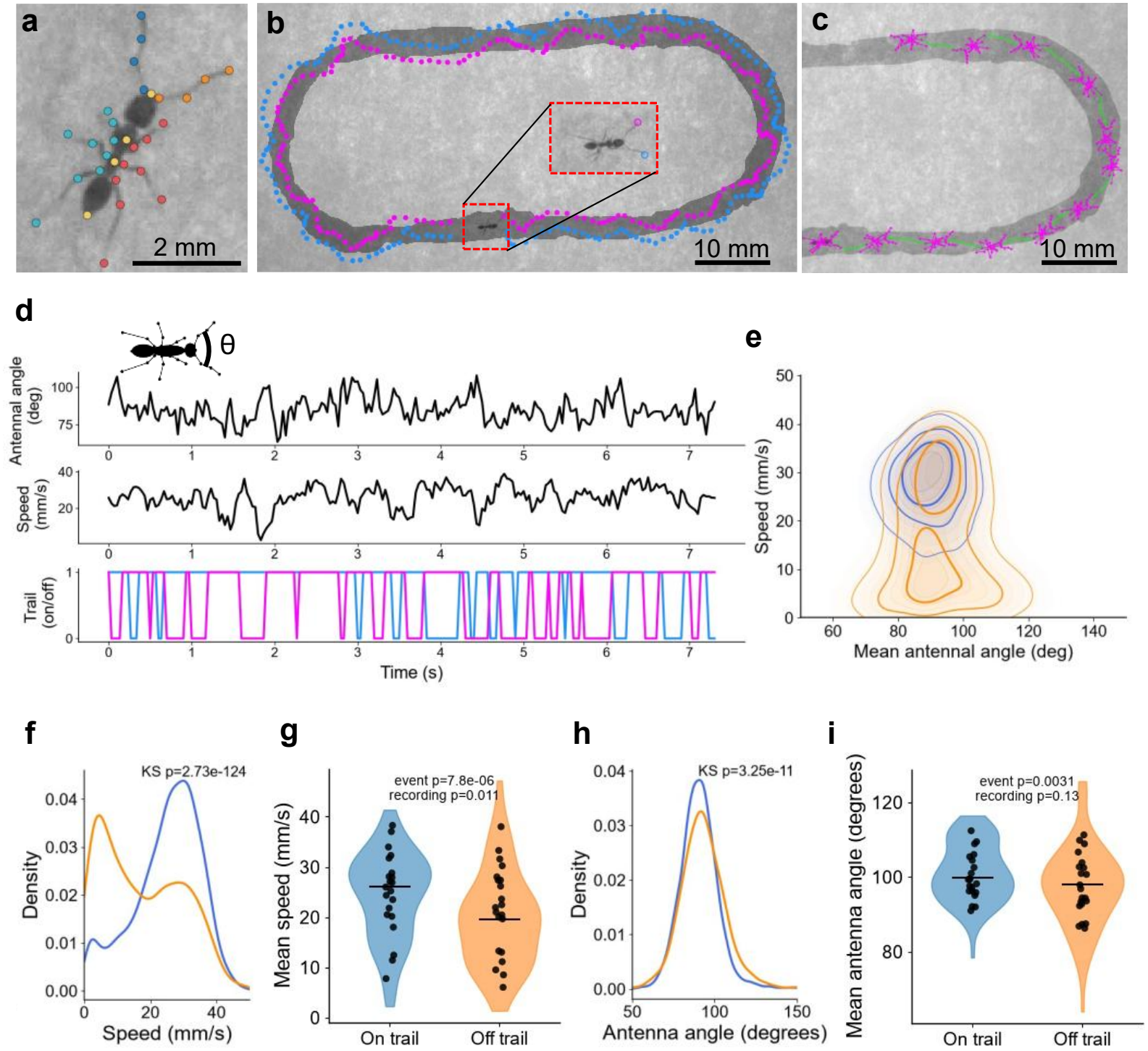
Postural dynamics during trail-tracking capture sensorimotor organization. (a) An example frame showing tracked body, leg, and antennal keypoints. (b) Representative trajectory along an oval pheromone trail, showing the positions of the head and left and right antennal tips relative to the trail, with the inset showing the resolution of the left and right antennal tips. (c) Representative ant posture shown every ninth frame (0.3 s) along a trail-following trajectory recorded at 30 Hz shown in (b). (d) Example time series of antennal angle, locomotor speed, and trail contact by the left (blue) and right (magenta) antennae. (e) Joint distributions of antennal angle and locomotor speed during on-trail (blue) and off-trail (orange) periods. (f,g) Distributions of speed (f) during on- and off-trail periods with mean speeds across sessions (g). (h,i) Distributions of antennal angle (h) during on- and off-trail periods with mean antennal angle across sessions (i). Paired comparisons before and after loss of trail contact are shown across individual transition events (*n* = 79) and recording-level averages (*n* = 21 ants). Distributional comparisons in (f,h) used two-sample Kolmogorov–Smirnov tests, and paired comparisons in (g,i) used Wilcoxon signed-rank tests.

Across recorded behavioral sessions, speed and antennal angle also varied jointly across on-trail and off-trail periods (Fig. 1e). Contacts with the trail nevertheless produced a pronounced shift in locomotion. The distributions of speed were significantly different between periods on and off the trail (Fig. 1f), with ants moving faster while on the trail. Notably, the distribution of off-trail speeds was bimodal, with one peak near zero and a second overlapping the distribution of speeds on the trail. This effect was preserved when transitions were summarized across bouts and across recordings: mean speed differed between on-trail and off-trail bouts at both levels of analysis (event-level *P* = 7.8 × 10^-6^; recording-level *P* = 0.011; Fig. 1g). The bimodality of the off-trail speed distribution was partly accounted for by the duration of contact loss. Ants maintained relatively high speeds during brief interruptions, whereas longer interruptions were associated with both a greater incidence of stopping and a reduction in walking speed during active locomotion (Fig. S1a-e). The fraction of fast off-trail observations changed little upon spatial dilation of the trail mask (Fig. S1f), suggesting that these observations were not simply attributable to the precise spatial definition of trail contact.

Although antennal configuration also depended on trail contact, the effect was less coherent across recordings. Antennal-angle distributions differed between on- and off-trail bouts (KS test, P = 3.25 × 10^-11^; Fig. 1h), and the event-level comparison of mean angle was significant (*P* = 0.0031); however, the corresponding recording-level comparison was not (*P* = 0.13; Fig. 1i). Thus, trail contact is associated most consistently with a change in locomotor speed, together with a more variable modulation of antennal configuration.

Both speed and antennal angle varied across recordings irrespective of trail geometries, with changes extending beyond periods of immediate trail contact (Fig. S2). Although the measurements were based on posture detected from the top, synchronized views from the side revealed vertical antennal movements during trail following (Fig. S3). Three-dimensional reconstructions show that antennae moved both laterally and vertically, indicating that planar antennal angle estimated from the top captures informative but only partial information about the spatial organization of antennal sampling.

Pheromone concentration also influences tracking behavior. With increasing pheromone concentration, ants remained closer to the center of the assigned trail band (trend test, *P* = 0.0156; Fig. S4a) and spent a greater fraction of time within higher-concentration bands (*P* = 0.0039; Fig. S4b). However, locomotor speed and antennal-angle distributions remained substantially overlapping across concentrations (Fig. S4c, d). Thus, while pheromone concentration influenced the spatial organization of tracking, it produced comparatively little change in how ants moved or positioned their antennae. These observations suggest that proximity to the trail and the organization of locomotor and antennal movements need not vary together. We therefore asked whether the apparently complex posture dynamics underlying these behavioral changes could be described by a smaller set of coordinated movement modes.

### Ant posture occupies a low-dimensional movement space

To identify structure in the postural repertoire without first imposing task-defined variables, we aligned measured postures to a common body-centered coordinate system and analyzed the relative positions of the antennae, legs, and body (Fig. 2a). The resulting distributions revealed substantial movement across many tracked keypoints, but these movements were strongly correlated. Principal-component analysis (PCA) showed that the first few dimensions accounted for most of the observed variance (Fig. 2b). Of the principal components (PCs), PC1 explained 49.9% of variance, PC2 23.0%, and PC3 10.3%; the next three components explained 3.7%, 2.5%, and 2.1%, respectively. Thus, the first six components together accounted for approximately 91.5% of measured postural variance.

**Figure 2.**
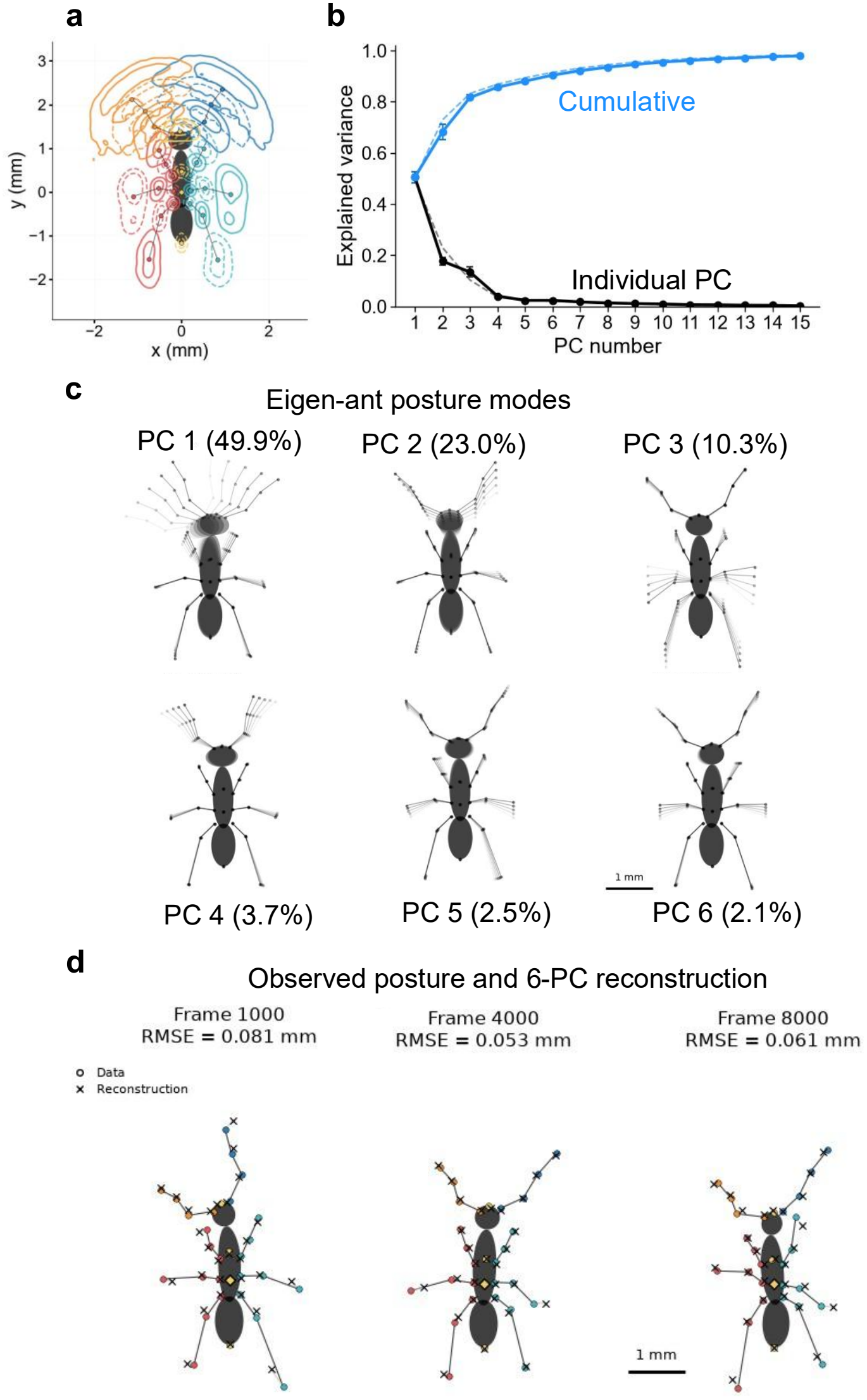
Low-dimensional structure of behavioral posture of ants during trail tracking. (a) Spatial distributions of body-aligned, leg, and antennal keypoints. (b) Fraction of postural variance explained by individual principal components (black) and cumulative variance explained (blue). Dashed lines indicate estimates from pooled data; solid lines and error bars indicate mean ± SEM across individual recordings. (c) Postural configurations corresponding to the first six principal components, showing the posture displacements from five evenly spaced PC scores (gray to black) spanning the 10^th^-90^th^ percentiles of that component. Percentages indicate the variance explained by each component. (d) Representative measured postures and their reconstructions using the first six principal components. Reconstruction errors are reported as root-mean-square error (RMSE); scale bar, 1 mm.

The individual modes corresponded to coordinated displacement of multiple body landmarks rather than motion of isolated points (Fig. 2c). Varying each component between the 10th and 90th percentiles of its observed scores revealed structured changes in body, leg, and antennal configuration, indicating that the principal components captured coordinated patterns of whole-body movement. The contributions of individual landmarks to these components were unevenly distributed (Fig. S5), with different modes emphasizing distinct combinations of body and appendage movements. PC1, PC2, and PC4 were dominated by antennal movements, whereas PC3 was predominantly associated with leg movements (Fig. S6a). PCs 5 and 6 contained more mixed contributions from the different anatomical groups. Importantly, this compact representation retained fine spatial information. Reconstruction of individual postures from the first six components closely matched the measured landmark configurations, with representative reconstruction errors of 0.081, 0.053, and 0.061 mm (Fig. 2d). The first six components accounted for approximately 98% of antennal variance compared with 73% of leg variance (Fig. S6b). Nevertheless, reconstruction errors stayed below 1 mm across all three anatomical groups (Fig. S6c). The remaining components therefore retain appreciable structure associated with leg movements despite accounting for relatively little of the total postural variance.

These results establish that the posture of a freely tracking ant can be compressed into a small number of dominant modes with little loss of spatial accuracy. Low dimensionality alone, however, does not establish that these modes are relevant to navigation. We therefore next asked whether particular dimensions of this posture space were systematically related to sensory contact and to the behavioral variables that changed during tracking.

### Posture tracks contact, locomotion, and antennal sampling

We next asked whether the low-dimensional posture space captured variables relevant to trail tracking. We examined the relationships between the first six principal components and three behavioral measures: trail contact, locomotor speed, and antennal angle (Fig. 3a–c). For each recording, postures were projected to the PCs reported in Figure 2. The PC scores and behavioral time series were averaged within centered 1-s windows, and the strength of their linear association was quantified by the squared Pearson correlation coefficient (r²). These relationships were markedly uneven across components. The head-overlap, which was estimated as the overlap of the head with the trail, was weakly but significantly associated with PC1, PC2, and PC4 (largest median for PC1, r² = 0.039; Fig. 3a). In contrast, speed and antennal angle were more strongly associated with specific PCs, with speed showing the strongest correlation with PC2 (r² = 0.355; Fig. 3b) and antennal angle showing the strongest correlation with PC4 (r² = 0.823; Fig. 3c).

**Figure 3.**
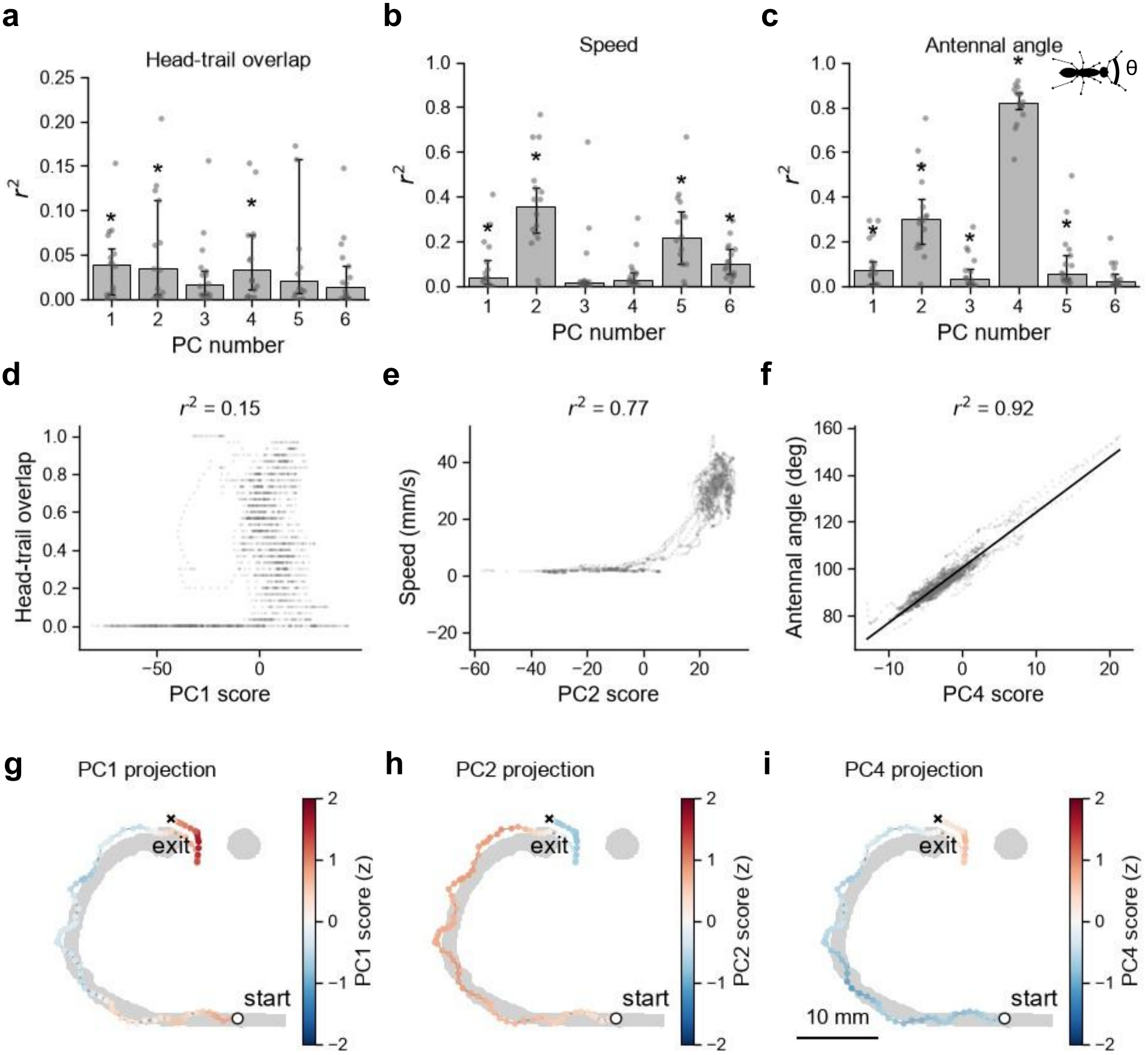
Distinct posture modes capture different aspects of trail-tracking behavior. (a–c) Recording-level r² values between the first six posture PCs and the 1 s-averaged trail contact signal (a), locomotor speed (b), and antennal angle (c). Bars show the median across recordings, gray points indicate individual recordings, error bars indicate bootstrap 95% confidence intervals, and asterisks indicate significant associations from a circular-shifted null model. (d–f) Example relationships between PC1 and head-overlap (d), PC2 and locomotor speed (e), and PC4 and antennal angle (f). Black lines show linear fits. (g–i) Spatial projections of standardized PC1 (g), PC2 (h), and PC4 (i) scores along a representative trajectory, illustrating the continuous expression of behavioral posture modes during tracking.

To test whether these associations depended on the precise temporal alignment, we circularly shifted trail-signal time series relative to posture. The procedure preserved the temporal structure of each signal while disrupting their alignment (Fig. S7). Although the r² values were small, the observed associations for PC1, PC2, and PC4 exceeded their respective 95% circular-shift null intervals, indicating a temporally specific relationship between these components and trail contact. These relationships of PCs were apparent when individual component scores were compared directly with behavioral measurements (Fig. 3d–f). Specifically, PC4 showed a pronounced relationship with antennal angle, even though its association with trail contact was comparatively weak. Additional analysis linked PC1 to bilateral trail input and showed that short-timescale fluctuations of PC3 were related to locomotor speed, possibly through the tripod gait motion patterns in the legs (Fig. S8). Projecting the strongest component scores onto the animals’ trajectories revealed that these modes varied continuously during the process of following the trail (Fig. 3g–i).

Together, these analyses provide a bridge between an unsupervised description of posture and interpretable variables of trail-following behavior. The same low-dimensional space that compactly describes body configuration contains partially separable dimensions associated with sensory contact, translational movement, and antennal positioning. This separation suggests that speed and antennal configuration can serve as complementary readouts of how ants regulate locomotion and active sensing while tracking.

### Trail geometry differentially recruits locomotor and antennal control

If speed and antennal angle reflect distinct components of trail-following control, different navigational demands need not affect them in concert. We therefore challenged ants with trails that varied in continuity, width, curvature, or the spatial organization of gaps and compared the resulting behavioral distributions (Fig. 4). Disrupting trail continuity affected both speed and antennal angle. Ants following dotted and continuous trails showed different speed distributions (KS test, *P* = 1.81 × 10^-5^; Fig. 4a,b) and a smaller but detectable difference in antennal-angle distributions (*P* = 0.0422; Fig. 4a,c). Trail width produced a different pattern. Speed distributions on thin and thick trails were not detectably different (*P* = 0.195; Fig. 4d,e), whereas antennal angle changed strongly with trail width (*P* = 8.08 × 10^-6^; Fig. 4d,f). Thus, a manipulation of the spatial extent of the signal altered antennal configuration without an accompanying detectable shift in speed. Speed and antennal-angle distributions differed when ants tracked regions of low and high trail curvature. Comparing portions of the spiral below and above a curvature threshold of |κ| = 0.06 mm^-1^ revealed differences in the pooled distributions of speed (*P* = 6.82 × 10^-13^; Fig. 4g,h) and antennal angle (*P* = 3.40 × 10^-59^; Fig. 4g,i). Finally, we designed a trail in which gap sizes progressively increased from left to right, such that ants traversing the trail in opposite directions experienced sequences of either increasing or decreasing gap sizes. Traversing direction shifted both speed (*P* = 1.18 × 10^-8^; Fig. 4j,k) and antennal-angle distributions (*P* = 7.49 × 10^-4^; Fig. 4j,l). The effects of trail geometry were also apparent in the structure of the tracking trajectories (Fig. S9). Compared with continuous trails, lateral excursions on dotted trails had larger amplitudes and lower dominant frequencies. Heading correlations also declined more rapidly with distance traveled on dotted trails.

**Figure 4.**
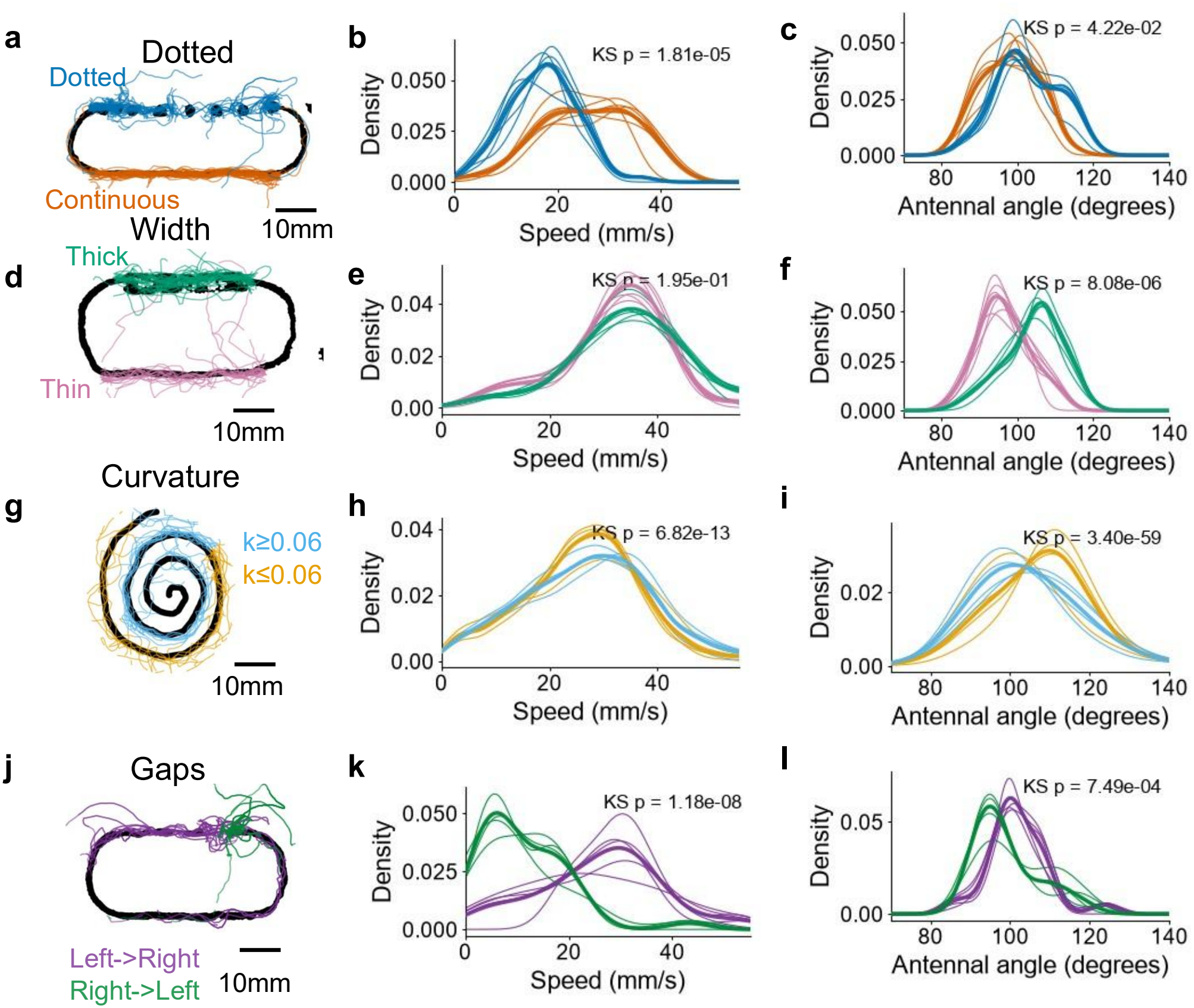
Trail geometry differentially recruits locomotor and antennal control. (a–c) Continuous vs dotted trails (*n* = 7 ants). (d–f) Thin vs thick trails (*n* = 6 ants). (g–i) Low- vs high-curvature regions of a spiral trail (*n* = 4 ants). (j–l) Traversal through increasing (*n* = 5 ants) vs decreasing gap sizes (*n* = 4 ants). For each comparison, the left panel shows representative trajectories, while the middle and right panels show distributions of locomotor speed and antennal angle, respectively. Thin lines represent individual recordings; thick lines indicate pooled distributions. *P* values are from two-sample Kolmogorov–Smirnov tests.

Bilateral antennal positioning was also associated with directional adjustments during trail following (Fig. S10). Differences in the distances of the left and right antennae from the trail were associated with subsequent body turning, revealing a temporal relationship between antennal asymmetry and reorientation (Fig. S10a-c). Antennal tip positions, angular deployment, and inter-antennal spacing also varied, for example between regions of low and high trail curvature (Fig. S10d-g). These observations further link the geometry of the trail to the coordination of antennal sampling and steering. We also examined how the geometric manipulations affected the sensory encounters of the ants (Fig. S11). Disrupting trail continuity reduced both the fraction of time in antennal contact with the trail and the frequency of encounters. In contrast, reducing trail width markedly decreased simultaneous contact by both antennae, with relatively little change in encounter frequency. Interruptions of antennal contact also tended to last longer on dotted trails (Fig. S11d).

The important feature of these manipulations is therefore not simply that altered trails change behavior. Rather, different geometric perturbations produce different combinations of locomotor and antennal responses. Trail width primarily altered antennal positioning in the measurements shown here, whereas discontinuity, curvature, and ordered gap structure affected both variables to differing degrees. These results argue against a single uniform response to tracking geometry difficulty. Instead, ants appear able to reweight separable components of a low-dimensional sensorimotor repertoire such as speed and antennal configuration according to the spatial structure of the sensory environment.

### Diverse tracking behaviors can emerge from shared rules of steering

The preceding analyses showed that ants adjust their locomotion and antennal movements to changes in trail geometry. Do these adjustments reflect different rules of sensorimotor control? To examine this, we constructed a closed-loop model of contact-guided lateral casting, in which agents advanced along the trail while making oscillatory lateral movements, as observed in tracking ants (Draft et al., 2018; Hangartner, 1967; Fig. S9). Left and right antennal contacts produced directional corrections, whereas sustained loss of contact increased casting amplitude and reduced forward speed. We estimated model parameters from behavioral measurements, including regression of lateral velocity against antennal contact states (see Methods). We applied each fitted controller (policy) to other trail geometries without changing its parameters (Fig. 5a,b).

**Figure 5.**
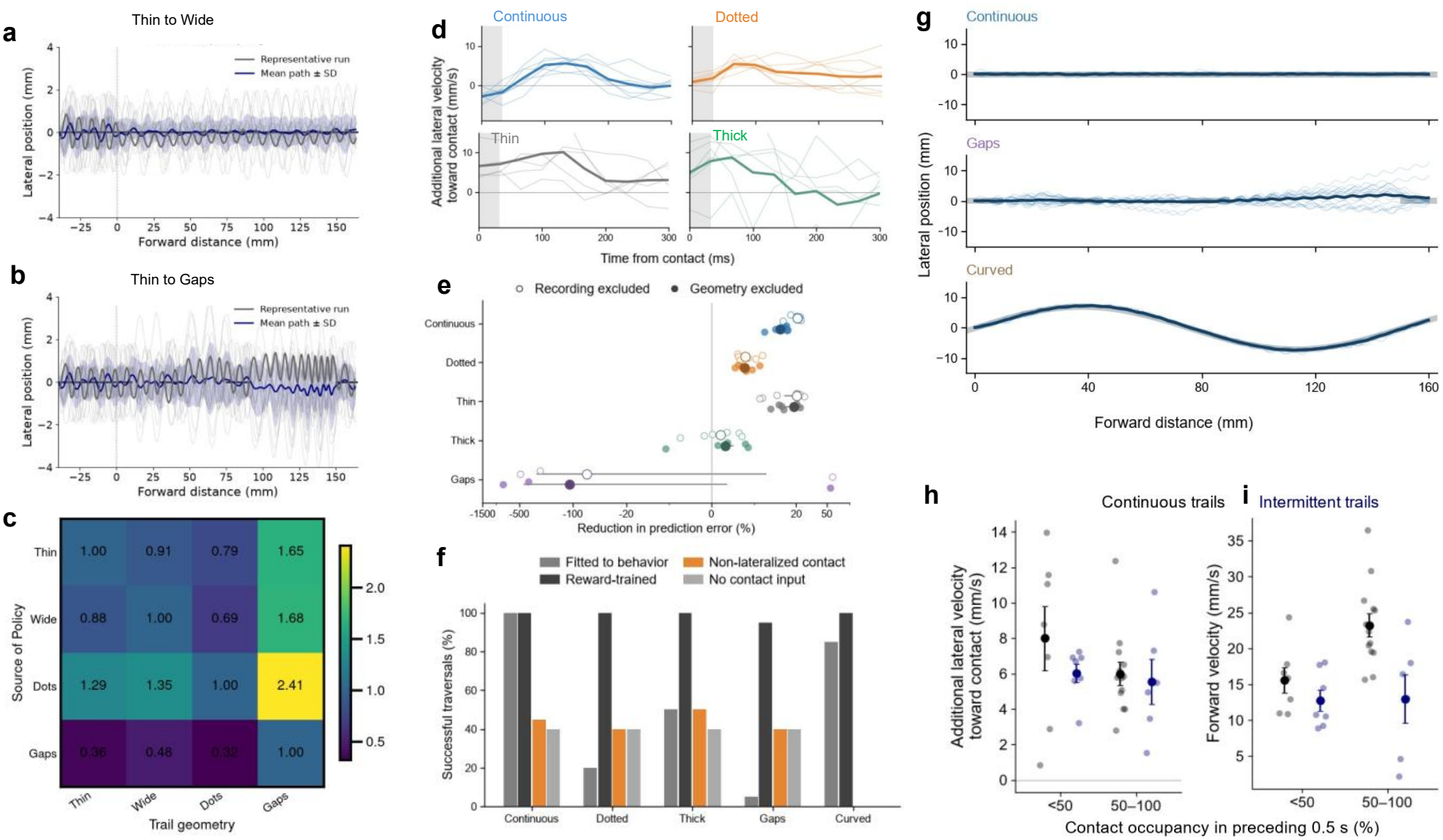
Diverse tracking behaviors can emerge from shared rules of steering. (a,b) Counterfactual simulations applying thin-trail policies to wide (a) and gapped (b) trails (transition at 0 mm, vertical dashed line). Light gray, individual runs; dark gray, representative run; blue line and shading, mean ± SD. (c) Normalized RMS lateral tracking error across policy sources (rows) and test geometries (columns), scaled to the geometry-matched policy (= 1). (d) Additional lateral velocity toward unilateral contact after accounting for recent kinematics and antennal configuration (gray shading, first frame interval). Thin lines, individual recordings; thick lines, recording means. (e) Mean squared prediction error reduction from adding contact side over a movement- and unsigned-contact baseline for withheld recordings (open circles) and withheld geometries (filled circles). Small circles, individual recordings; large circles, aggregate estimates; horizontal bars, leave-one-recording-out range. (f) Successful traversals (%) across five trail geometries for the pooled behavioral policy, reward-trained controller, and variants lacking lateralized contact or all contact input. (g) Trajectories generated by the shared reward-trained controller across three representative trail geometries (gray shading, trail; light blue, individual runs; dark blue, mean trajectory of runs reaching each forward position). (h,i) Additional lateral velocity toward contact (h) and forward velocity (i) following unilateral contact, stratified by contact occupancy over the preceding 0.5 s on continuous (black) and intermittent (blue) trails. Small points, recording means; large circles and error bars, mean ± SEM across recordings. Neither measure differed significantly between occupancy bins within either trail group (Holm-adjusted Wilcoxon tests, P ≥ 0.23).

The transfer of policies across geometries was markedly asymmetric (Fig. 5c). Policies inferred from thin and wide trails transferred well between the two geometries (normalized tracking errors of 0.91 and 0.88) and performed better on trails with dots, with a lower tracking error, than the policy inferred from these trails (0.79 and 0.69). All three policies produced larger errors on trails with gaps (1.65, 1.68, and 2.41). Conversely, the policy inferred from trails with gaps produced substantially lower errors when applied to thin and wide trails and trails with dots (0.36, 0.48, and 0.32, respectively). Thus, a policy inferred from behavior on a particular trail did not necessarily yield the lowest tracking error on that trail. However, differences in fitted policies may reflect differences in the sensory and motor states sampled on each trail rather than differences in the underlying rules of sensorimotor control. We therefore asked whether the relationship between antennal contact and subsequent movement could be conserved across trail geometries.

Following unilateral antennal contact, ants moved laterally toward the contacting antenna more than predicted from their recent locomotion and antennal opening (Fig. 5d). Including the side of antennal contact improved predictions of subsequent lateral movement on standard-width continuous trails, thin trails, and trails with dots, even when the corresponding geometry and associated recordings were excluded from model fitting (Fig. 5e). This improvement was smaller on thick trails, where the greater prevalence of bilateral contact may reduce the directional information provided by individual contacts. Including the side of contact improved prediction considerably more than including contact alone, whereas recent contact history and geometry-specific response terms contributed relatively little additional improvement on these trails (Fig. S12a,b). The predictive relationship depended on the temporal alignment of contact and movement (Fig. S12c) and was also apparent in lateral movement relative to the body axis and in body turning (Fig. S12d).

Including contact side did not improve predictions on trails with gaps (Fig. 5e, S12a,b). We therefore examined the sensory and motor histories represented in these recordings. Both geometries introduced interruptions in the trail, but the spaces between successive dots were uniform, whereas the gaps in the other trail varied in length. The available observations from trails with gaps were predominantly associated with high recent contact occupancy, unlike those from trails with dots (Fig. S13a). Fewer test observations had comparable histories in the training data when we considered both sensory and motor variables rather than sensory variables alone (Fig. S13b). Excluding both intermittent geometries from model fitting preserved the predictive contribution of contact side on trails with dots, whereas direct transfer between the two geometries was poor (Fig. S13c). The limited number and range of observations from trails with gaps made it difficult to distinguish differences in sensorimotor control from differences in the sensory and motor states sampled.

We next compared responses to unilateral contact on continuous trails (uninterrupted trails of different widths) and intermittent trails (trails with dots or gaps) as a function of contact occupancy over the preceding 500 ms. Ants steered toward the contacting antenna at both low and high occupancy in both groups, and we detected no significant difference in steering between occupancy bins within either group (Fig. 5h). At high occupancy, ants on continuous trails moved considerably faster than those on intermittent trails (23.2 ± 1.6 vs 13.0 ± 3.4 mm/s; Fig. 5i), yet exhibited steering responses of similar magnitude toward the contacting antenna (6.0 ± 0.7 vs 5.6 ± 1.3 mm/s; Fig. 5h). We also detected no significant differences in antennal opening between occupancy bins within either group (Fig. S13d). Thus, substantial differences in forward locomotion were not accompanied by comparably large differences in directional steering.

Finally, we asked whether a single sensorimotor policy was sufficient to track trails of different geometries. Rather than fitting the controller to the movements of ants, we optimized the parameters by rewarding successful trail traversal across different geometries (see Methods). The reward-trained controller successfully tracked continuous trails of different widths, trails with dots or gaps, and curved trails without geometry-specific changes in its parameters. Removing directional contact information or all contact information substantially impaired tracking performance (Fig. 5f). The same controller generated distinct tracking trajectories across different trail geometries (Fig. 5g). Thus, flexibility in tracking behavior need not require diversity in the underlying rules of steering.

## Discussion

Trail following requires the continuous, concerted coordination of sensory sampling and locomotion. By relating antennal encounters with a spatially defined pheromone trail to whole-body posture and movement, our analyses reveal a compact sensorimotor organization and how it varies with the geometry of the trail.

### Trail tracking is a continuously regulated sensorimotor behavior

Following a pheromone trail is often described at the scale of the path. Within this framework, an ant is either engaged with the trail, deviates from it, or loses it altogether. Our measurements show that substantial behavioral structure exists below this level. Even during successful progression, the antennae repeatedly enter and leave the trail vicinity, locomotor speed changes, and whole-body posture varies continuously. Direct antennal contact with the trail, operationally defined by spatial overlap, is associated with a pronounced shift in speed, whereas the accompanying change in antennal angle is smaller and less consistent across recordings (Fig. 1f–i). The dependence of locomotion on the duration of contact loss further suggests that the motor response to an interruption is not determined solely by the instantaneous presence or absence of contact (Fig. S1).

The importance of bilateral antennal information in pheromone-guided orientation has long been recognized. Classical experiments involving antennal manipulation demonstrated that ants use comparisons between their antennae to maintain orientation along chemical trails (Hangartner, 1967; Schöne and Strausfeld, 1984). Models of osmotropotactic orientation subsequently showed how differences in chemical stimulation could be translated into turning responses (Calenbuhr and Deneubourg, 1992; Gomez-Marin et al., 2011). These studies established a link between antennal information and steering, but did not characterize how antennal configuration, locomotor speed, and whole-body posture vary together during tracking.

Our results contrast with Perna et al. (Perna et al., 2012), who reported that Argentine ants adjusted their turning in relation to locally estimated pheromone concentration while walking speed was largely unaffected. This difference may arise because their measurements relied on estimates of pheromone concentration during trail formation, whereas ours relate contact with an experimentally defined trail to ongoing locomotion. Speed modulation may therefore depend on the presence or loss of sensory contact rather than varying simply with local pheromone concentration, a distinction that requires direct testing. Previous work has also shown that pheromone information and prior route experience can jointly influence walking speed and path straightness in ants (Czaczkes et al., 2011).

The sensory input available to a trail-following ant is partly generated by its own movement. Forward motion determines how rapidly new portions of the trail are encountered, whereas antennal movements determine where the chemical environment is sampled relative to the head and body. The broad distribution of antennal configurations within both contact and non-contact periods suggests that the antennae continue to explore the local environment even when the animal is nominally ’on’ the trail. Comparable interactions between sensory sampling and movement have been described in insect chemotaxis (Gomez-Marin et al., 2011). Draft et al. (Draft et al., 2018) identified distinct antennal sampling strategies in carpenter ants, including sinusoidal, probing, and close trail-following patterns, and showed that antennal sampling contributes to steering. Our results extend this perspective to the relationship between antennal movements, whole-body posture, and locomotion, while the geometric manipulations reveal conditions under which antennal configuration and forward speed change differently. The central point is therefore not a simple sensory-to-motor sequence, but a closed sensorimotor loop in which movement continuously alters the evidence available for the next movement.

### Low-dimensional posture provides an intermediate description of tracking

At first sight, the posture of a walking ant is highly complex. The six legs, two antennae, head, thorax, and abdomen generate many measurable degrees of freedom, yet approximately 91.5% of the variance in the aligned landmark coordinates was captured by the first six principal components (Fig. 2b). Such compression is not, by itself, surprising. Walking imposes strong biomechanical and coordinative constraints, and complex animal movements have previously been described within relatively low-dimensional behavioral spaces (Berman et al., 2014; Kain et al., 2013; Stephens et al., 2008). In ants, the organization of stepping patterns is strongly constrained by locomotor mechanics, with changes in speed and curvature producing systematic adjustments in stride kinematics while preserving aspects of tripod coordination (Zollikofer, 1994). The value of the low-dimensional representation lies instead in whether it exposes structure relevant to tracking behavior.

Different directions within posture space were associated with different behavioral quantities. Antennal angle was strongly associated with PC4, locomotor speed was moderately associated with PC2, and trail contact showed only weak associations with individual PCs (Fig. 3a–f). Changes in walking speed are themselves accompanied by coordinated changes in insect locomotor kinematics (Clifton et al., 2020a; Wosnitza et al., 2013; Zollikofer, 1994). It is therefore not surprising that one of the posture components is associated with walking speed. Interestingly, variation in antennal angle is captured by a different postural component. Although we do not interpret these axes as corresponding to discrete motor commands, their separation allows us to ask whether changes in sensory sampling are accompanied by changes in locomotion, and how this relationship depends on trail geometry.

Mapping the posture dimensions onto the animal’s physical trajectory shows that these coordinated patterns vary continuously during tracking (Fig. 3g–i). The behavioral organization revealed here is therefore better described as continuous modulation within a structured posture space than as switching among a few discrete motifs.

### Locomotion and antennal sampling respond differently to changes in trail geometry

The strongest evidence that locomotion and antennal sampling can be adjusted differently comes from the experiments where trail geometry was varied. If altered trails simply shifted ants along a single axis from easy to difficult tracking, changes in speed and antennal configuration should tend to covary across manipulations. Instead, width, discontinuity, and curvature produced distinct combinations of behavioral responses (Fig. 4). This argues that the ant does not respond to all departures from an ideal trail with a common global adjustment (Jackson et al., 2004; Perna et al., 2012).

Trail width provides the clearest dissociation. Broadening the trail produced a strong shift in antennal angle without a detectable change in traversal speed. A broader signal increases the region in which an antenna can contact trail material without necessarily changing the route that the animal must traverse. The selective change in antennal configuration is therefore consistent with an adjustment in sampling geometry rather than a nonspecific slowing or speeding of the ant (Draft et al., 2018). Consistent with this interpretation, the difference in sensory encounters between thin and thick trails was particularly pronounced for bilateral contact rather than encounter frequency (Fig. S11). Earlier work on bilateral pheromone sensing and models of trail orientation likewise emphasizes the importance of the spatial distribution of chemical stimulation across the antennae (Calenbuhr and Deneubourg, 1992; Hangartner, 1967; Schöne and Strausfeld, 1984; Steck et al., 2011). These results do not, however, establish that ants explicitly estimate trail width.

Discontinuity and curvature impose different demands. A discontinuity interrupts access to pheromone information, whereas curvature changes the relation between the animal’s current heading and the continuation of the trail. Both manipulations were associated with changes in speed and antennal configuration. On straighter portions, recent heading provides a reasonable approximation of the upcoming path; as curvature increases, persistence along the same heading becomes progressively less effective (Jayakumar and Murthy, 2022; Reddy et al., 2022b). Curved walking is itself accompanied by systematic changes in ant stepping kinematics, including shortening of stride length on the inside of a turn (Zollikofer, 1994). Postural changes associated with curvature may therefore reflect both the demands of moving along a curved trail and those of sampling it. Changes in antennal configuration could enlarge or redirect the region sampled around the head, while changes in speed could alter the time available for repeated contacts and reorientation.

The concentration experiments provide a complementary distinction between sensory availability and sensorimotor adjustments. Increasing pheromone concentration changed the fraction of time ants spent near the trail, while speed and antennal-angle distributions remained largely overlapping across conditions (Fig. S4). Together with the width experiments, these observations suggest that different features of the sensory environment can influence tracking engagement and the organization of sampling behavior in different ways. This flexibility is likely to matter under natural conditions, where trail concentration, substrate geometry, degradation, and interruptions can vary independently and unpredictably (Czaczkes et al., 2015).

### Gap traversal raises the possibility of history-dependent tracking

Gaps in the trail pose a qualitatively different problem because the sensory signal is locally absent. Once an ant leaves the last detectable portion of the trail, current pheromone contact can no longer specify where the route continues (Reddy et al., 2022b). Successful traversal may therefore rely on some combination of persistence in the preceding movement, active search after signal loss, and information carried forward from recent trail encounters. The changes in locomotion and antennal configuration on discontinuous trails suggest that ants adjust their behavior when direct sensory support becomes unreliable.

Behavior near the analyzed gap transition differed according to the direction in which ants traversed the sequence, and traversal direction also determined the gap structure experienced immediately beforehand (Fig. 4j–l). This observation raises the possibility that recent trail history influences how the animal responds when contact is lost. The importance of such temporal information has previously been demonstrated in walking flies, where the timing of odor encounters biases navigational decisions and the spatiotemporal structure of odor signals provides information about odor motion (Demir et al., 2020; Kadakia et al., 2022). Ants can also combine pheromone information with other sources of navigational information, including learned route information (Collett et al., 2025, 2003; Czaczkes et al., 2013, 2011). However, learned route memory and the retention of recent sensory encounters are not necessarily the same process. The present directional comparison cannot distinguish history dependence from other positional or directional differences.

The generalization of the directional sensorimotor transformation across several trail geometries suggests that differences in tracking behavior need not entail corresponding differences in the underlying rules of sensorimotor control (Fig. 5). The same directional response to an antennal encounter, for example, could generate different patterns of movement depending on the frequency and spatial organization of encounters. Whether other components of tracking behavior, particularly those expressed during prolonged interruptions of sensory contact, can similarly be accounted for by shared sensorimotor transformations remains an open question.

### Limitations, implications, and future directions

First, the relationships between posture dimensions and behavioral variables are observational. The geometry experiments demonstrate that locomotion and antennal configuration can dissociate at the behavioral level, but they do not establish that the corresponding posture dimensions are independently controlled motor variables. Causal tests combining controlled changes in walking speed with mechanical or sensory perturbations of antennal sampling (for example, by immobilizing antennal joints) could determine whether one component of behavior can be altered while the other remains intact.

Second, the experiments differ in their statistical unit of analysis. The discontinuity and width comparisons summarize individual traversals, whereas the curvature analysis contains many temporally adjacent framewise samples. Hierarchical analyses accounting for repeated measurements within recordings and, where possible, recordings within ants and colonies will be important for establishing the magnitude and consistency of geometry-dependent adjustments (Aarts et al., 2014; Hurlbert, 1984). Third, the current pose representation is predominantly planar. Our preliminary three-dimensional reconstructions reveal substantial vertical antennal movements during tracking (Fig. S3). The planar antennal opening angle therefore captures only part of the spatial organization of sensory sampling.

More generally, the geometric manipulations used here alter several sensory statistics at once. Width changes the spatial extent and likely the probability and duration of contact, whereas curvature changes both route geometry and the temporal sequence of contacts. Experiments that independently manipulate concentration, spatial extent, continuity, and recent history will be needed to identify which sensory features drive each behavioral adjustment. The contribution of recent sensory history, for example, could be tested by examining responses to identical gaps preceded by continuous or progressively intermittent trails, while accounting for differences in approach speed, heading, and position. Lastly, the generalization of a directional sensorimotor transformation over short timescales does not establish that the complete policy underlying sustained tracking is shared across trail geometries.

### Concluding summary

More broadly, these results suggest a way to connect behavioral dimensionality with sensorimotor control. Low-dimensional posture provides more than just a compact description of movement. In ants tracking a trail, the posture space contains partially separable components related to forward locomotion and antennal sampling, which can be differentially modulated as trail geometry changes. This organization offers a parsimonious solution to a difficult navigational problem: coordinating many degrees of freedom through a much smaller set of movement modes while retaining sufficient flexibility to respond differently to distinct features of the environment. The next mechanistic question is therefore how recent sensory evidence and trail geometry shape these coordinated patterns of movement so that an ant remains coupled to a route whose position and reliability continually change.

## Methods

### Animals

Ants were collected from the UCSB campus in Santa Barbara, CA (See Figure S2a), USA, during the summer months of July and August. Trail pheromone was extracted freshly as described below. Ants were maintained in a plastic tube with pieces of dead wood and leaves collected from the collection site. Ants were randomly picked and collected freshly each day. Data from 31 ants have been used here, with each ant being run only in one session.

### Preparation of trail pheromone

Ants used to prepare trail extract were cold-anesthetized for approximately 5 min at −20 °C, after which the abdomens were removed with a razor blade. Around 7 abdomens were dissected into a cold microfuge tube and combined with 0.25 ml of 70% ethanol and mechanically crushed with a pestle. After briefly being vortexed, 25 µl of fountain pen ink was added. The ink helped visualize the trail. Extract was stored at 4 °C and used at best up to another 3 days.

### Behavioral arena and trail presentation

Trail-following behavior was recorded on an acrylic sheet on which a sheet of heavy index paper was attached on which the pheromonal trail was painted. The arena was illuminated from below and above using 850 nm LED arrays that were driven using a power supply. Acrylic walls supported by aluminum struts ensured that air currents were minimal. Custom geometries were hand painted using a fine hairbrush and included continuous trails and trails in which continuity, curvature, or gap structure was varied. Recording continued for 20 minutes or until the ant abandoned tracking. Each ant was only tested once and then returned to its natural habitat. A deposited trail was used for multiple animals for no longer than approximately 2 hours.

### Video acquisition

Behavior was recorded from above at 30 frames per second using an Oryx camera (FLIR) equipped with a C-mount Onyx lens (Schneider-Kreuznach). For the 3D reconstructions simultaneous recordings were obtained from the side using a Grasshopper camera (FLIR) also mounted with a C-mount Turquoise lens (Schneider-Kreuznach). The ant was maintained in focus in the side view using custom-written code that dynamically adjusted the focal plane of an electrically tunable lens (EL-16-40-TC, Optotune) through a voltage-controlled lens driver (TR-CL180, Gardasoft). Spatial calibrations of 22 pixels mm^-1^ and 8 pixels mm^-1^ were used for the top and side views, respectively. Three-dimensional antennal trajectories were reconstructed by combining forward and vertical coordinates from the side view with lateral coordinates from the synchronized top view. Reconstructed trajectories were aligned to their initial positions, and median trajectories were calculated across individual tracking bouts. This calibration was applied to all kinematic measurements expressed in physical units.

### Pose estimation and tracking quality control

Body posture was estimated from video using DeepLabCut v2.3 (Mathis et al., 2018). The tracked landmarks comprised the head; four positions along each antenna; three landmarks on each of the six legs; two thoracic landmarks; and a posterior abdominal landmark. DeepLabCut output was imported from CSV files containing x position, y position, and likelihood for each landmark. The most distal antennal landmarks (antanna_L4 and antanna_R4 in the analysis files) were used to quantify antennal trail contact and inter-antennal angle. Frames were first screened using DeepLabCut likelihood of the head landmark. When head likelihood was <0.6, all landmark coordinates for that frame were set to missing values. An approximate body centroid was then calculated on each frame as the mean x and y position across the tracked landmarks. To identify gross pose-estimation errors, landmark positions were expressed relative to this centroid, and their radial distances were compared with empirically defined, landmark-specific upper bounds. Frames in which any tested landmark exceeded its corresponding bound were excluded from subsequent analyses.

### Extraction of the pheromone trail

The spatial position of the pheromone trail was estimated directly from the behavioral video. For each recording, 20 frames were sampled uniformly from the second half of the video and converted to grayscale. A pixelwise median image was computed across these frames and smoothed with a 501 × 501-pixel Gaussian kernel. The unsmoothed median image was subtracted from the smoothed background image to enhance the locally dark trail relative to slowly varying illumination. The resulting image was thresholded at an intensity difference of 3 to generate a binary trail mask. The mask was cleaned by morphological opening with a 10 × 10-pixel elliptical structuring element followed by morphological closing with a 20 × 20-pixel elliptical structuring element. Where required, the automatically detected trail mask was manually corrected before behavioral measurements were extracted.

### Trail overlap and antennal contact

For each frame, the position of the head and the two distal antennal landmarks was registered to the binary trail mask. Landmark coordinates were rounded to the nearest image pixel and the value of the corresponding mask pixel was sampled. This yielded separate binary time series describing overlap of the head, left distal antenna, and right distal antenna with the detected trail. For analyses comparing behavior during direct trail contact and non-contact, a frame was defined as being in antennal contact with the trail when either distal antenna overlapped a positive trail-mask pixel. Frames in which neither distal antenna overlapped the mask were classified as non-contact frames. In contrast, analyses relating posture principal components to trail position used head–trail overlap, defined as the binary spatial overlap of the tracked head position with the trail mask. For analyses of transitions from tracking to loss of contact, bouts were identified using a minimum preceding tracking interval of 2 s, during which at least 75% of frames were classified as tracking, and a minimum loss interval of 1 s. Analysis windows were limited to 5 s, and successive events were separated by at least 1 s.

For analyses of locomotion during interruptions of antennal contact, contiguous periods of non-contact were identified independently of the transition criteria described above. Locomotor speed was analyzed as a function of both the total duration of an interruption and the elapsed time since contact loss. Only complete interruptions were used for analyses conditioned on total duration, whereas interruptions with a known onset were included in elapsed-time analyses. Stationary periods were defined as those with speeds below 2 mm s^-1^ and were excluded when calculating mean walking speed. To assess sensitivity to the spatial definition of contact, non-contact observations were progressively restricted to frames in which both antennal tips exceeded a specified distance from the trail mask (0–1 mm). The fractions of observations classified as stationary, slow walking (2 to <10 mm s^-1^), or rapid walking (≥10 mm s^-1^) were calculated for each recording.

### Locomotor speed and antennal configuration

Locomotor speed was calculated from frame-to-frame displacement of the landmark centroid. For consecutive valid centroid positions, Euclidean displacement was converted from pixels to millimeters using the spatial calibration and multiplied by the acquisition rate of 30 Hz to obtain speed in mm s^-1^. Speed values ≥100 mm s^-1^ were treated as tracking errors and discarded. Antennal configuration was quantified as the angle subtended by vectors extending from the head to the distal left and right antennal landmarks. The vectors were normalized and the enclosed angle was calculated from their dot product; the two-dimensional cross product was used to determine angle sign. Angles were expressed in degrees. Analyses of antennal separation used the magnitude of this angle unless otherwise specified. The processing pipeline additionally calculated frame-to-frame changes in body orientation from the vector joining the posterior abdomen to the head.

### Posture alignment and principal-component analysis

Posture variability was analyzed with principal-component analysis (Pearson, 1901). To analyze posture independently of the animal’s position and orientation in the arena, landmark coordinates were transformed into a body-centered coordinate system. Body orientation was defined by the vector from the second thoracic landmark (thor2) to the abdomen landmark, and all thor2-centered coordinates were rotated into a common orientation. The thor2 landmark was excluded from the posture feature set. Postures were sampled from 2,000 evenly spaced valid frames from each of the 7 dotted-trail recordings. The aligned x coordinates of all included landmarks were concatenated with their corresponding y coordinates to form a posture vector. Frames containing missing posture coordinates were excluded. Each coordinate feature was mean-centered, and the covariance matrix was calculated as XᵀX/N, where X is the centered frame-by-feature matrix and N is the number of pooled fitted frames. Eigenvalues and eigenvectors were obtained with numpy.linalg.eigh (Harris et al., 2020) and ordered by decreasing eigenvalue. The fraction of variance explained by each principal component (PC) was calculated as its eigenvalue divided by the sum of all eigenvalues, and PC scores were obtained by projecting the centered posture matrix onto the corresponding eigenvectors.

To visualize the posture changes represented by each PC, the mean aligned posture was displaced by the observed range (10^th^-90^th^ percentile) of the corresponding PC scores. These positions therefore represent the range of scores observed along each PC. The first six PCs were retained for the analyses shown. To quantify the anatomical contributions to individual PCs, squared eigenvector coefficients were summed separately for coordinates corresponding to antennal, leg, and body landmarks and normalized by the sum across all coordinates within each PC. The cumulative fraction of variance explained within each anatomical group was calculated by weighting the summed squared eigenvector coefficients for that group by the corresponding eigenvalues, summing these contributions over the retained components, and normalizing by the total variance of the group. Reconstruction accuracy was evaluated on recordings not used to fit the PCs by calculating the root-mean-square coordinate reconstruction error for each anatomical group as a function of the number of retained components.

### Relationship between posture and behavioral variables

To relate low-dimensional posture to trail-associated behavior, aligned postures from 17 recordings were projected down to the top PCs. The relationships between each of the first six PCs and head–trail overlap, locomotor speed, and antennal angle were evaluated separately using correlation analysis. For each recording, we calculated the squared Pearson correlation (r²) between each of the first six smoothed PC scores and smoothed head–trail overlap, locomotor speed, or antennal angle. Recording-level r² values were summarized by their median, with 95% confidence intervals calculated from 10,000 bootstrap samples. We used 1,000 shifts to form a null distribution of the median r² for each PC and behavioral variable. Empirical *P* values were adjusted with the Benjamini–Hochberg method across all 18 PC-by-variable tests. For visualization, linear regression lines were fitted to the selected PC–behavior relationships in the recording with the largest r². To examine the relationship between PC1 and lateral trail input, regression slopes were estimated for individual recordings and compared against zero using a two-sided one-sample t-test.

### Analysis of trail continuity and width

To compare behavior on continuous and discontinuous portions of the trail, spatial regions corresponding to each trail type were defined in image coordinates and traversals were identified from the head trajectory. For each accepted traversal, a 2-s interval (60 frames) following entry into the relevant region was extracted, and mean locomotor speed and mean antennal angle were calculated over the interval. The resulting traversal-level distributions were compared between continuous and discontinuous regions.

Variable-width trails were analyzed similarly. Spatial regions corresponding to the narrow and broad portions of the trail were defined from the arena image, and traversals were identified from the head trajectory and direction of motion. A 1-s interval (30 frames) following entry into each region was retained, and mean speed and mean antennal angle were calculated for each traversal before comparison between width conditions.

### Analysis of trail curvature

For spiral trails, the binary trail image was skeletonized to obtain an approximately one-pixel-wide centerline. Connected centerline coordinates were ordered along the trail and a smooth representation of x and y position as a function of arc length was obtained by spline fitting. Local curvature magnitude, |κ|, was calculated from spatial derivatives of the fitted centerline and converted to mm^−1^ using the image calibration.

For each behavioral frame in which the ant was within 5 mm of the trail, the closest position on the reconstructed centerline was identified with a k-dimensional tree (scipy.spatial.cKDTree), and the curvature at that location was assigned to the behavioral sample. For the categorical analysis, samples were divided at |κ| = 0.06 mm^−1^ into lower- and higher-curvature groups. Speed and antennal-angle distributions were then compared between the two curvature ranges.

### Analysis of ordered gaps

Behavior around the ordered gap sequence was analyzed by defining a spatial region around the relevant gap transition and identifying crossings from the head trajectory. Crossings were classified by traversal direction. A 2-s window (60 frames) associated with the crossing was extracted; because the two directions approached the same spatial transition from opposite sides, the implemented analysis used the interval preceding entry for one direction and the interval following entry for the other. Mean speed and mean antennal angle were calculated for each crossing and compared between traversal directions. This analysis tests whether behavior associated with passage through the ordered gap structure differs with direction of traversal; it does not by itself isolate effects of sensory history from the local geometry of the gap.

### Analysis of antennal encounters

The temporal and bilateral organization of antennal contact was quantified separately for each recording and trail geometry. Contact occupancy was calculated as the fraction of valid frames in which at least one antenna contacted the trail, and bilateral contact as the fraction in which both antennae simultaneously contacted the trail. Encounter frequency was calculated from the number of transitions from non-contact to contact per unit time. Distributions of contact-loss durations were calculated from interruptions for which both onset and termination were observed. Recording-level measurements were summarized separately for each trail geometry.

### Analysis of locomotor trajectories

Casting amplitude and frequency were estimated from contiguous head trajectories lasting at least 2 s. Lateral displacement was calculated relative to the trail centerline or, where unavailable, the principal longitudinal axis of the trajectory. Casting frequency was defined as the frequency of maximal spectral power between 0.5 and 6 Hz in the detrended lateral displacement. Casting amplitude was calculated as √2 times the standard deviation of lateral displacement following band-pass filtering over the same frequency range. Segment-level estimates were averaged within each recording, weighted by segment duration. Spatial correlations of heading were calculated as the mean cosine of the difference between movement directions, expressed relative to the local longitudinal axis, at positions separated by a specified distance along the trajectory. Heading correlations were restricted to periods of locomotion exceeding or equal to 5 mm/s.

### Sensorimotor model and counterfactual policy transfer

We constructed a closed-loop antennal-contact-guided casting model with parameters estimated from tracked ants (30 frames s⁻¹; 22 px mm⁻¹). Agents advanced along the known trail axis at an ant-specific baseline forward speed, *vᵢ*, while lateral velocity followed *v*⊥(*t*) = *c(t)* + *A(t)* sin φ(*t*), where *c*, *A*, and φ denote the cast-center velocity, amplitude, and phase. Velocities were estimated from head displacements parallel and perpendicular to contiguous tracking segments. Cast frequency, *fᵢ*, was estimated from the dominant lateral-velocity spectral peak (0.5–6 Hz), and Gaussian phase noise was introduced at each time step (SD 0.05 rad frame⁻¹). Baseline amplitude, *A*₀,ᵢ, was estimated as √2 times the RMS of band-pass-filtered lateral velocity (0.6–1.5 *fᵢ*) during or shortly after unilateral contact. Sensory input consisted of binary left and right antennal contacts, determined by antennal overlap with the active trail. Simulated antennae were separated by each ant’s mean antennal opening angle. Sensorimotor delays and steering gains were estimated by regressing lateral velocity against contact states at lags of 1–12 frames, controlling for cast phase. The lag maximizing the left–right coefficient difference defined the delay, and half this difference defined the steering gain, *gᵢ*. Unilateral contact shifted the cast center toward the contacted side (±*gᵢ*), whereas bilateral contact centered the cast and scaled its amplitude by a fitted factor. Without contact, the cast center decayed at a fitted per-frame rate (0.5–0.98), and amplitude increased beyond an empirically estimated persistence interval, up to four times baseline. Unilateral contact probabilistically reset cast phase, with reset probabilities estimated from post-contact phase concentration (set to zero for fewer than eight onsets). Following loss of contact beyond the persistence interval, forward velocity decreased according to *v*∥ (*s*) = *vᵢ*[0.36 + 0.64 exp(−*s*/2.15)], where *s* is the elapsed time beyond this interval in seconds. Slowdown parameters were estimated from ants navigating dotted trails and applied uniformly across policies. Forward velocity returned to baseline upon renewed contact. Ants with steering gains directed away from contact were excluded, and baseline casting amplitudes were iteratively calibrated to match empirical in-band amplitudes in closed-loop simulations on the original geometry. Policies inferred from thin, wide, dotted, and gapped trails were transferred unchanged across four simulated geometries: continuous trails 2 or 8 mm wide, 30-mm dots separated by 30-mm gaps, and 2-mm-wide trails containing 20-, 30-, and 60-mm gaps, over a track extending from −40 to 165 mm. Each policy–geometry combination comprised 20 simulations, with ant-specific policies sampled with replacement, randomized initial cast phases, and normally distributed initial lateral offsets (mean 0, SD 0.3 mm). Runs terminated at the track end or upon exceeding ±25 mm laterally. Tracking error was quantified as the root-mean-square lateral deviation from the trail centerline, extended continuously across gaps, and normalized to the error of the corresponding geometry-matched policy (normalized error = 1); completion probability was also recorded. As forward progression was constrained to the known trail without independent heading dynamics, the simulations assessed lateral tracking and sensory reacquisition rather than turning, heading estimation, or route recovery. Normalized errors were interpreted alongside casting amplitude because reduced lateral excursions can lower error independently of successful tracking.

### Empirical prediction of directional movement

To examine the relationship between antennal contact and subsequent movement, head displacements were expressed in a local coordinate system defined by the direction of travel over the preceding six frames (200 ms). Mean lateral velocity over the subsequent six frames was predicted from the preceding 15 frames (500 ms) of locomotor kinematics, antennal configuration, and sensory information. Successive prediction windows were separated by three frames, and windows spanning missing observations or having preceding forward speeds below 2 mm s^-1^ were excluded.

Models were fitted using ridge regression (regularization parameter, 0.08), with predictors standardized using training data and observations weighted to give equal total weight to each training recording. Sensory predictors included current contact state, bilateral contact, recent contact occupancy, encounter frequency, and elapsed time since contact. Directional information was represented by the difference between left and right antennal contact, both at the prediction time and averaged over the preceding four and 15 samples. Models containing geometry-specific terms additionally included geometry-dependent intercepts and sensory interactions.

Predictive performance was evaluated by withholding individual recordings or entire trail geometries together with their associated recordings. The contribution of each predictor group was quantified as the percentage reduction in mean squared prediction error relative to the preceding model. Sensitivity to individual recordings was assessed by repeating the analysis after their exclusion. To examine temporal specificity, the alignment of contact signals relative to movement was systematically varied between −200 and +200 ms and compared with predictions obtained using circularly shifted contact signals. Additional analyses quantified lateral movement relative to measured body orientation and predicted changes in body orientation.

To examine generalization across intermittent trails, models were additionally evaluated after jointly excluding dotted and gapped trails and their associated recordings from training, and by reciprocal transfer between these two geometries. Overlap between sensory histories was quantified by identifying observations with identical current contact and contact-history censoring states, and with differences not exceeding 100 ms in elapsed time since contact, 0.2 in contact occupancy and bilateral contact fraction, one contact onset, and 4/15 in mean left–right contact difference. Joint sensory and motor matching additionally required differences not exceeding 8 mm s^-1^ in mean speed, 20° in antennal angle, and 12 mm s^-1^ in final forward and lateral velocities.

To examine the dependence of directional steering on recent sensory experience, we identified transitions into unilateral antennal contact and quantified contact occupancy over the preceding 500 ms. Events were divided into two groups according to whether contact occupancy was below or at least 50%. Uninterrupted trails of different widths were grouped as continuous trails, and trails with dots or gaps were grouped as intermittent trails. Directional steering was quantified from the additional lateral velocity toward the contacting antenna after accounting for recent locomotion and antennal configuration. Forward velocity and antennal opening were measured over the corresponding response interval. Measurements were summarized within recordings, and occupancy bins were compared within each trail group using paired Wilcoxon signed-rank tests with Holm correction across comparisons.

### Reward-trained sensorimotor controller

To examine whether a common sensorimotor controller could support tracking across different trail geometries, we implemented a controller in which forward speed, heading, lateral casting, and antennal opening were updated using binary antennal contact and recent contact history. Unlike the counterfactual model described above, heading evolved independently of the trail axis. A single set of controller parameters was optimized across multiple trail geometries using the cross-entropy method, with 24 iterations, 56 candidate parameter sets per iteration, and 16 simulated episodes per candidate. The objective rewarded forward progression near the trail, antennal contact, and successful traversal, while penalizing deviations from the trail. Information about the trail centerline was available to the reward function but not to the controller.

Tracking performance was evaluated in 20 simulations per controller and geometry. A traversal was considered successful if the agent reached a forward position of 160 mm and remained within 5 mm of the nominal trail centerline for at least 80% of the preceding trajectory. The contribution of sensory feedback was examined by removing directional contact information or all antennal contact information without reoptimizing the controller parameters. For comparison, the behavior-fitted controller in Fig. 5f used parameters estimated from pooled behavioral recordings and was evaluated in the same simulator and under the same traversal criteria.

### Statistical analysis

Distributional comparisons were performed using two-sided, two-sample Kolmogorov–Smirnov tests implemented in SciPy (scipy.stats.ks_2samp) (Virtanen et al., 2020). Locomotor speed and antennal angle before and after loss of trail contact were compared using paired Wilcoxon signed-rank tests at the event level (79 events) and after averaging across events within individual recordings (21 ants). Event-level comparisons were considered exploratory because multiple events were obtained from individual ants. For the antennal-contact analysis, the test compared framewise measurements obtained during contact and non-contact periods. For the continuity, width, and gap analyses, the values entering the tests were calculated for individual traversal windows. For the curvature analysis, comparisons were performed on framewise samples assigned to lower- and higher-curvature regions. For the concentration experiments, the fraction of time spent within each concentration band, relative to time spent within the selected tracking region, and the median absolute distance from the band center were calculated for individual recordings. Differences across concentrations were assessed using Friedman tests, with Holm correction across the two tests. For the distance analysis, bands containing fewer than 30 frames were excluded, and only recordings with measurements at all five concentrations were retained. Concentration-dependent trends were additionally assessed using an exact sign-flip test of recording-level slopes against log₂ concentration. Exact *P* values are reported in the corresponding figure panels and Results.

## Software

Video recordings were acquired using Bonsai 2.8 (Lopes et al., 2015). Behavioral processing and analysis were performed using custom scripts in a Python 3.11 environment.

## Data and code availability

Core analysis scripts are available at https://github.com/Kevin-Sean-Chen/tracking_ants; full datasets and figure-reproduction code are available from the corresponding author upon reasonable request and will be made public upon publication.

## Acknowledgements

We thank Ed Soucy and Yuwei Li for advice on the behavioral apparatus; Juliana Serena and Cameron Pauletto for technical assistance; and Jacob Zavatone-Veth for helpful discussions and comments on the manuscript. We also thank Ryan Draft, Abby Finkelstein, Shlesha Richhariya, and Nicola Rigolli for comments on the manuscript. This research was supported in part by the Gordon and Betty Moore Foundation Grant No. 2919.02 and NSF grant PHY-2309135 to the Kavli Institute for Theoretical Physics (KITP) and NTT Research (A47994). K.S.C. was supported by a Kavli Postdoctoral Fellowship.

## Author Contributions

K.S.C., P.Y., I.K., B.S., V.N.M., and S.J. conceived the project. K.S.C., P.Y., I.K., and S.J. performed all the experiments and extracted posture of the ants and the trail. S.J. designed and built the initial experimental behavioral apparatus and wrote the acquisition pipeline. K.S.C. performed all the major behavioral analysis with input from P.Y., I.K., and S.J. Additional behavioral analyses and models were developed by K.S.C. and S.J. with input from all authors. K.S.C. and S.J. wrote the initial draft manuscript with edits and inputs from all the authors.

## Supplementary Figures

**Figure S1.**
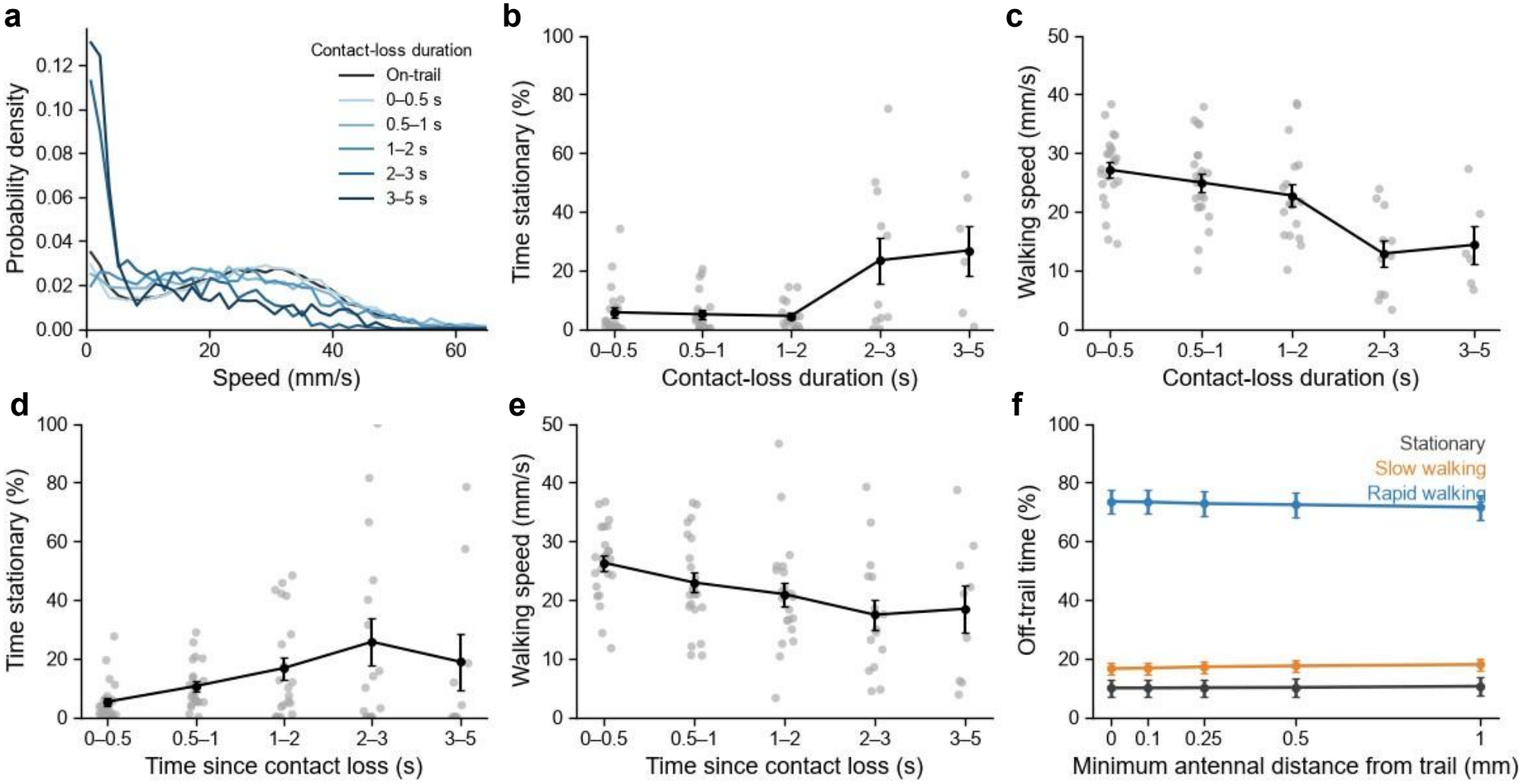
Locomotor dynamics during interruptions of antennal contact. (a) Distributions of locomotor speed during trail contact and during interruptions of different durations. (b,c) Percentage of time spent stationary (b) and mean walking speed (c) as functions of contact-loss duration. (d,e) Corresponding measurements as functions of elapsed time since the most recent antennal contact. Stationary periods were defined as those with speeds below 2 mm/s and were excluded when calculating walking speed. (f) Percentage of off-trail time spent stationary, walking slowly (2 to <10 mm/s), or walking rapidly (≥10 mm/s), as a function of the minimum distance of either antennal tip from the trail. Increasing the distance threshold progressively excludes observations close to the trail. Gray points in (b-e) indicate individual recordings. Summary points and error bars in (b–f) indicate the mean ± SEM across recordings.

**Figure S2.**
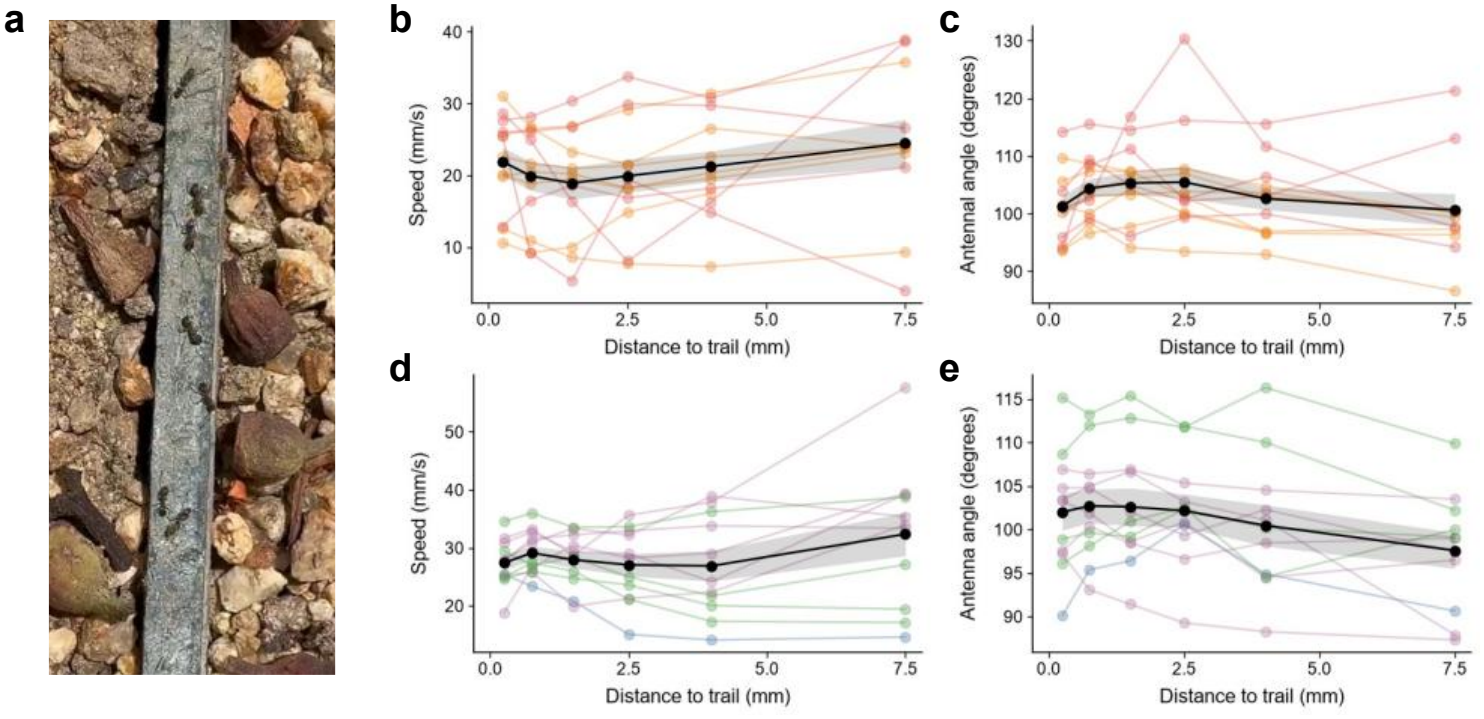
Locomotor speed and antennal configuration vary with distance from the trail. (a) Photograph of ants following a natural trail at the collection site. (b,c) Locomotor speed (b) and antennal angle (c) as functions of distance from the trail for ants navigating dotted and gapped trails. (d,e) Corresponding measurements for ants navigating other trail geometries. Colored lines represent individual ants; black lines show the mean across ants, with gray shading indicating variability across ants.

**Figure S3.**
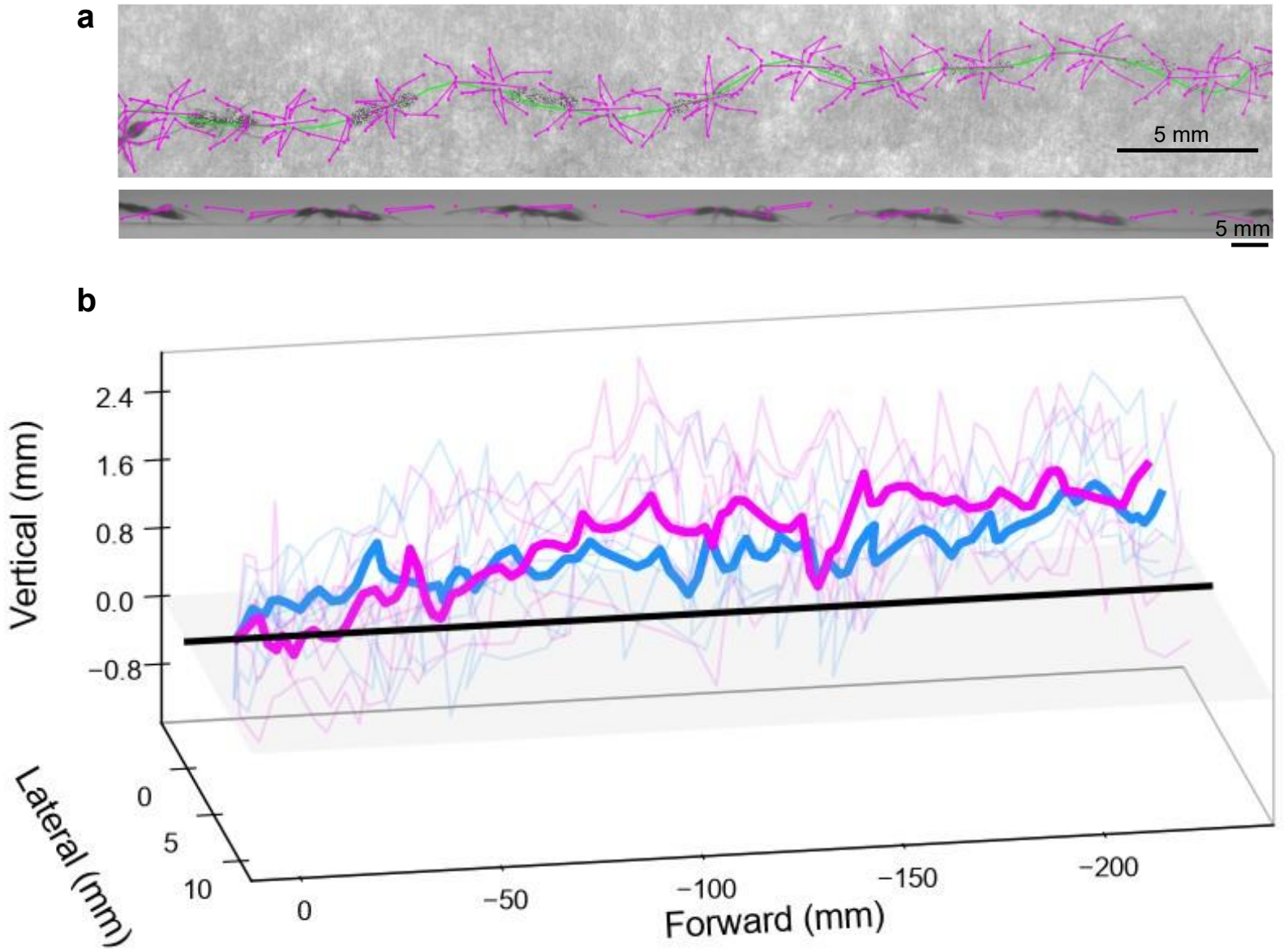
Three-dimensional antennal movements during trail tracking. (a) Representative synchronized top- and side-view images showing reconstructed antennal positions during locomotion. (b) Three-dimensional trajectories of the left (blue) and right (magenta) antennal tips during trail following. Thin lines show individual trajectories; thick lines show summary trajectories. The gray plane indicates the ground, and the black line indicates the trail.

**Figure S4.**
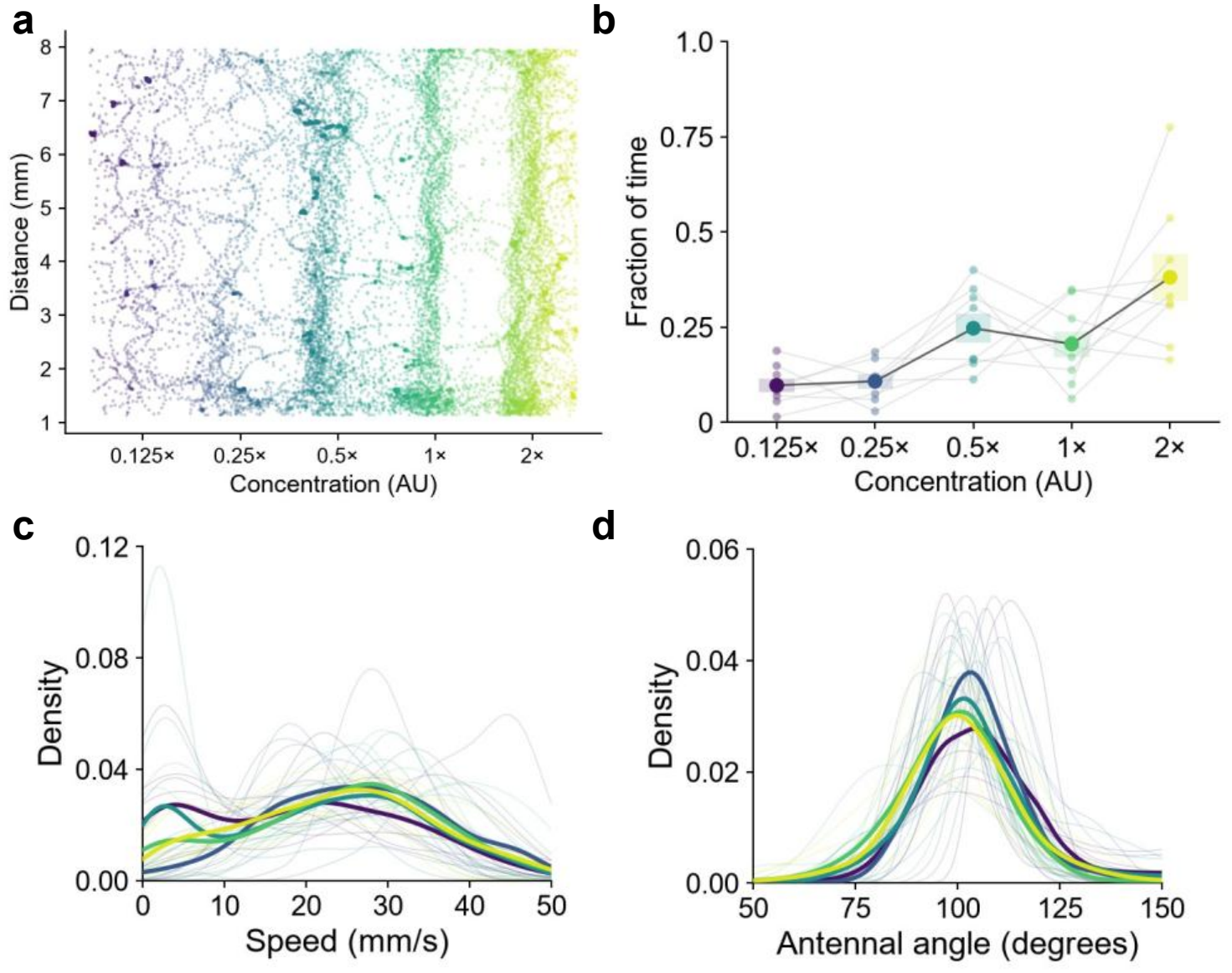
Pheromone concentration influences trail occupancy and sensorimotor behavior. (a) Spatial distribution of antennal sampling across trails of different pheromone concentrations. Median absolute distances from the centers of the corresponding concentration bands were compared across seven ants. (b) Fraction of time spent within each concentration band (*n* = 9 ants). Occupancy differed across concentrations (Friedman test, Holm-adjusted *P* = 0.0039). (c,d) Distributions of locomotor speed (c) and antennal angle (d) across concentrations. Colors indicate concentration, with individual recordings shown by thin lines and pooled distributions by thicker lines.

**Figure S5.**
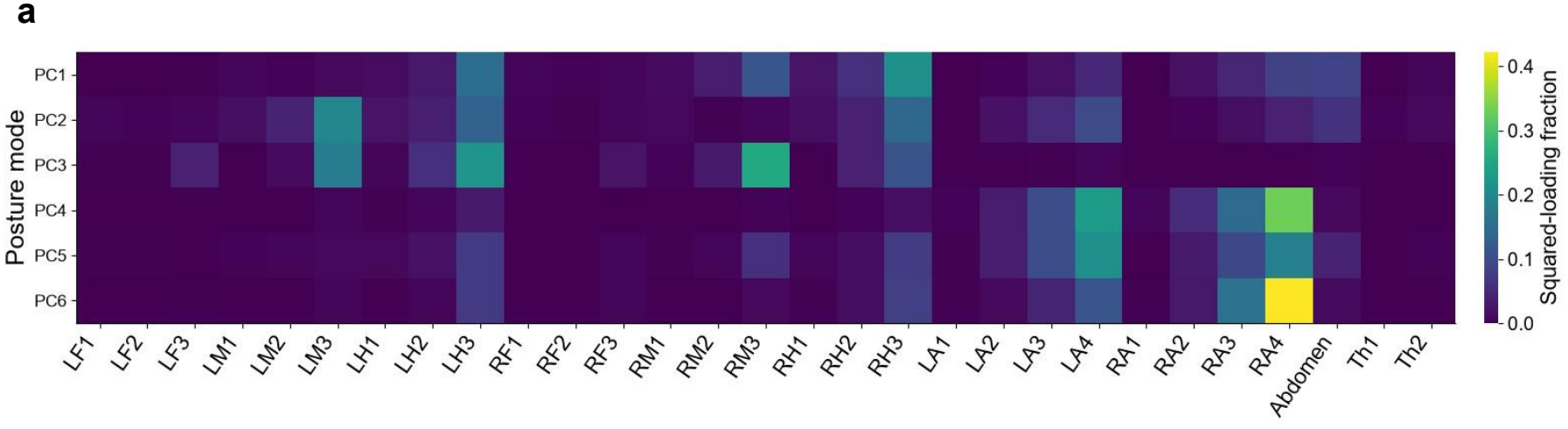
Anatomical contributions to the principal components of posture. (a) Heatmap showing the contribution of each tracked landmark to the first six principal components. Contributions are calculated from the summed squared loadings of the horizontal and vertical coordinates of each landmark, normalized within each component. Warmer colors indicate larger contributions to the corresponding posture mode.

**Figure S6.**
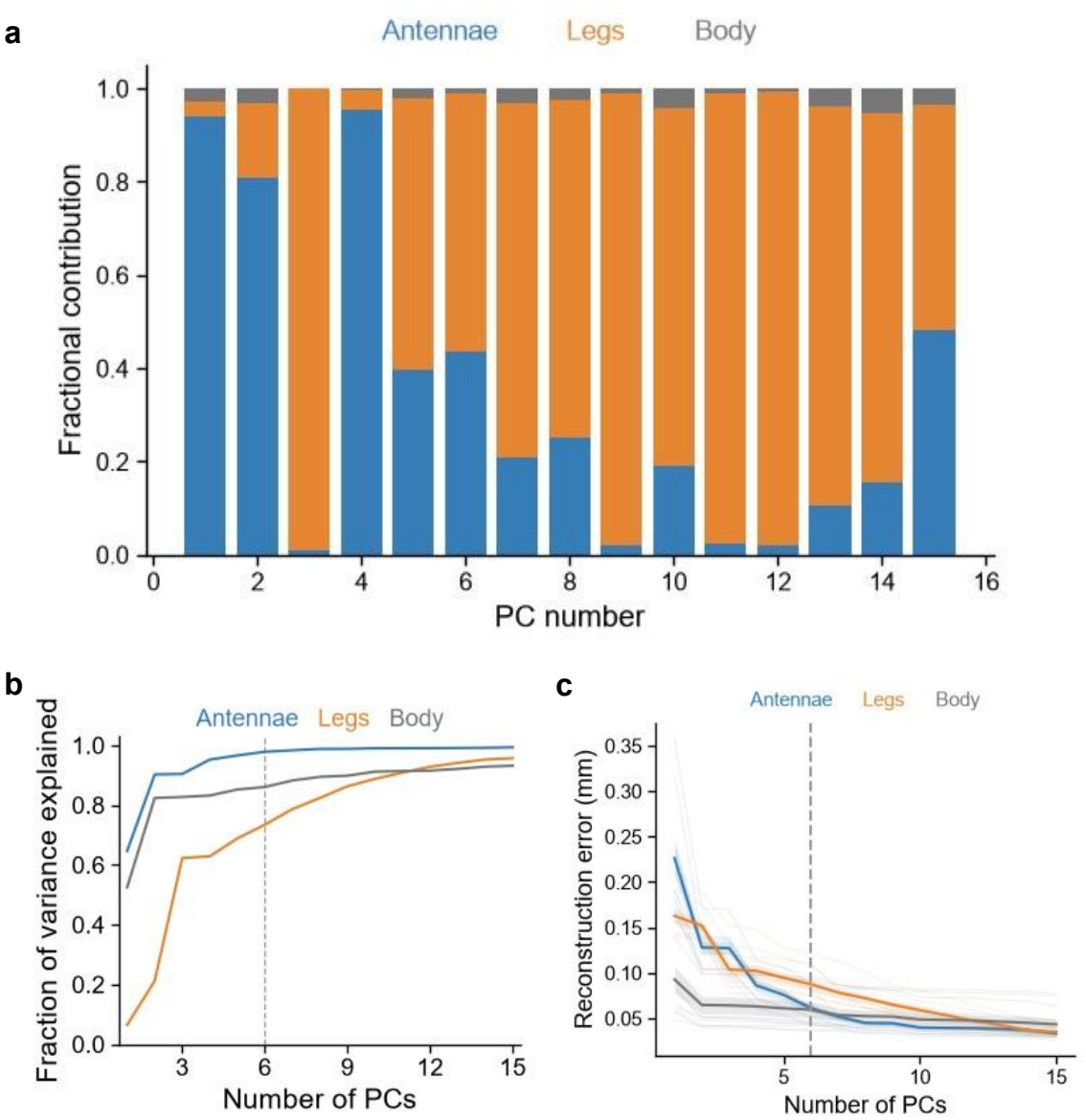
Anatomical contributions to the low-dimensional representation of posture. (a) Relative contributions of antennal, leg, and body landmarks to the first 15 principal components, calculated from the summed squared loadings of coordinates within each anatomical group and normalized within each component. (b) Cumulative fraction of variance explained within each anatomical group as a function of the number of retained components. (c) Root-mean-square coordinate reconstruction error for each anatomical group, evaluated on recordings not used to fit the principal components. Thin lines in (c) indicate individual recordings, thick lines indicate the mean across recordings, and shading indicates SEM. Vertical dashed lines indicate the six components retained for subsequent analyses.

**Figure S7.**
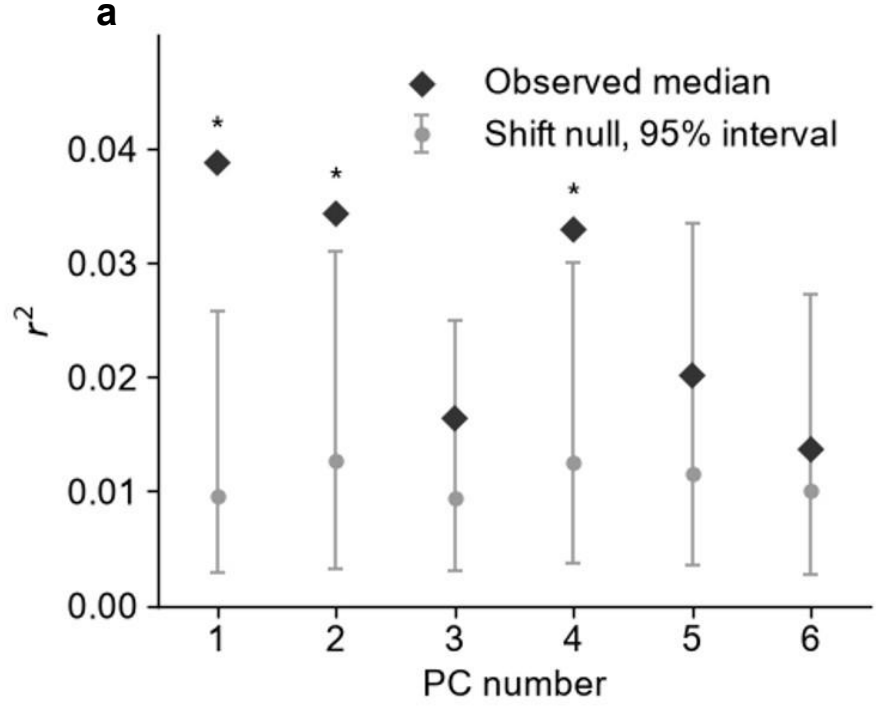
Temporal alignment between posture and trail contact exceeds a circular-shift control. r² values between trail contact and each of the first six posture components. Diamonds indicate observed median values across recordings. Gray circles and error bars indicate the median and 95% interval of the circular-shift null distribution. Circular shifts disrupt the temporal alignment between posture and trail contact while preserving the temporal structure of each signal. Asterisks indicate significant associations after Benjamini–Hochberg correction across 18 tests.

**Figure S8.**
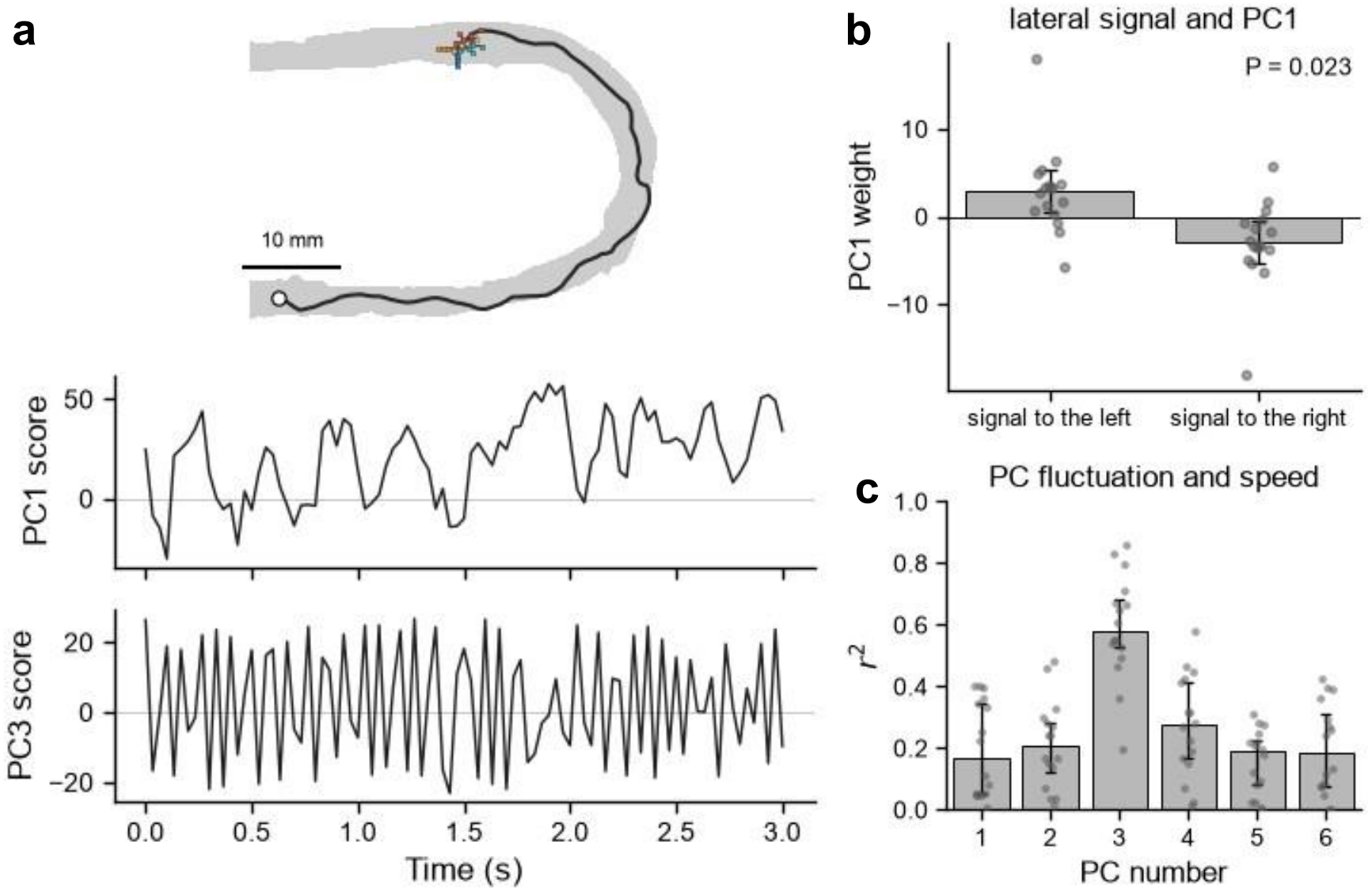
Posture-component dynamics reflect steering to lateral trail signal and tripod gait pattern. (a) Example three-second head trajectory over the trail, with the final tracked posture and the corresponding PC1 and PC3 scores. (b) Relationship between lateral trail input and PC1. Points indicate recording-level regression weights for left and right trail input. Bars and error bars indicate the mean and 95% confidence interval across recordings. The *P* value is from a two-sided one-sample t-test of recording-level regression slopes against zero. (c) r² values between speed and the 1-second window fluctuation (standard deviation of the PC scores) of each posture component. PC3, which is related to leg motion shown in Fig. 2, has the strongest correlation. Points indicate individual recordings; bars and error bars indicate the median and bootstrapped 95% confidence interval across recordings.

**Figure S9.**
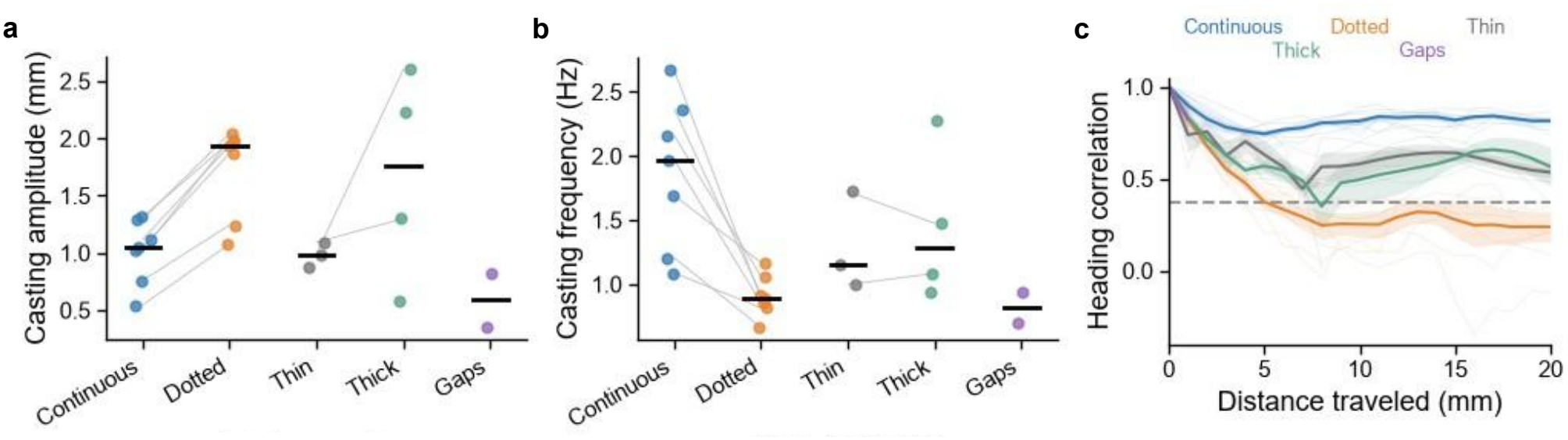
Spatial and temporal organization of locomotor trajectories across trail geometries. (a) Amplitude of lateral casting movements, estimated from band-pass-filtered lateral head displacement. (b) Dominant frequency of lateral casting movements, estimated from the power spectrum of lateral head displacement between 0.5 and 6 Hz. Points in (a,b) represent individual recordings, gray lines connect paired measurements, and horizontal black lines indicate medians across recordings. (c) Correlation of heading as a function of distance traveled. Thin lines indicate individual recordings, thick lines indicate the mean across recordings, and shading indicates SEM. The horizontal dashed line indicates a correlation of 1/e.

**Figure S10.**
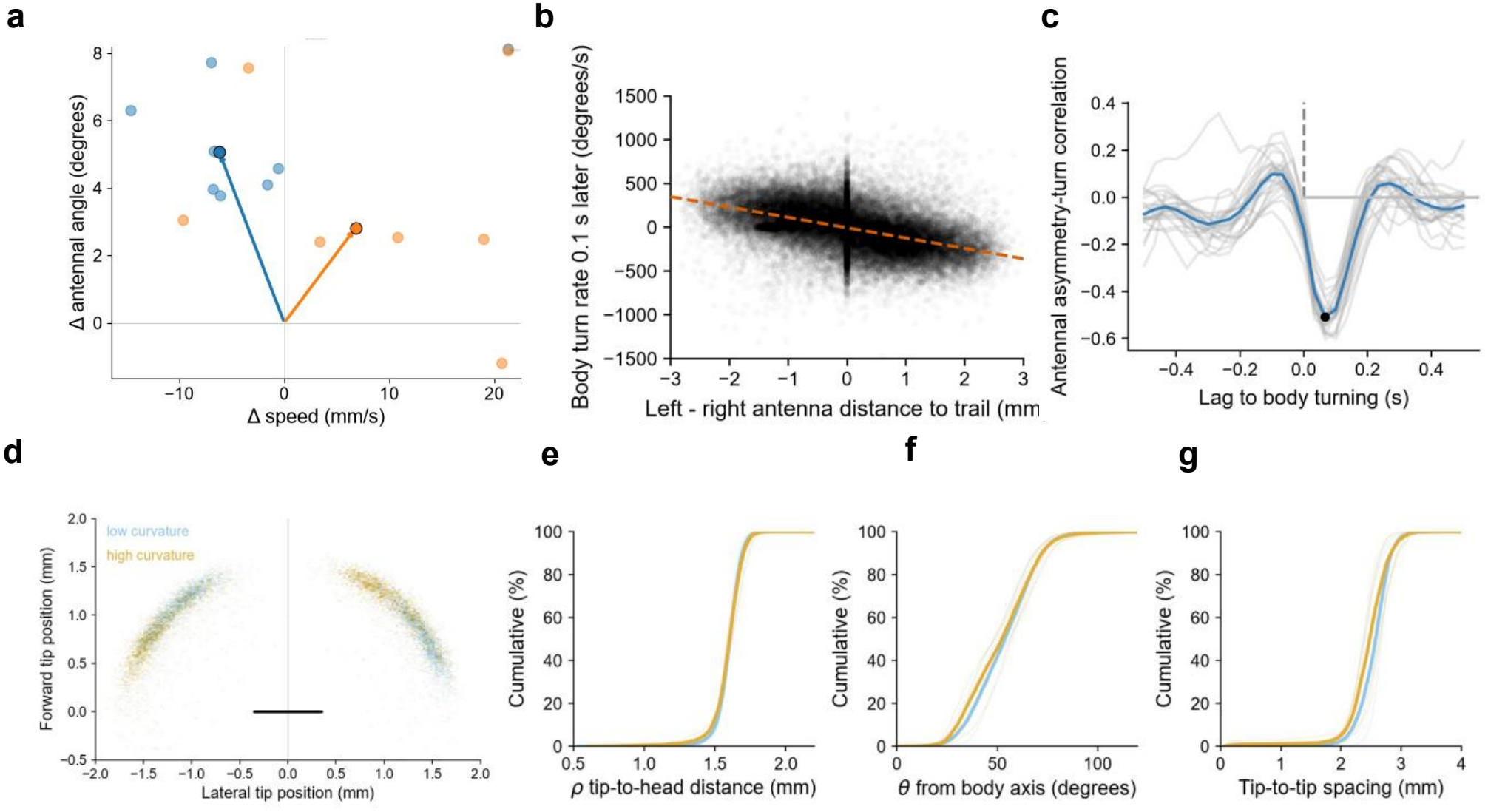
Antennal asymmetry is associated with turning and trail curvature. (a) Changes in antennal angle and locomotor speed during trail tracking. (b) Relationship between left–right antennal distance asymmetry and body turning 100 ms later. The dashed orange line indicates the linear fit. (c) Temporal cross-correlation between antennal distance asymmetry and body turning. Thin gray lines show individual recordings, and the thick blue line shows the population summary. The black dot marks the minimum of the cross-correlation, corresponding to a delay of approximately 67 ms between antennal asymmetry and subsequent body turning. The vertical dashed line indicates zero lag. (d) Antennal tip positions relative to the head in regions of low (blue) and high (yellow) trail curvature. (e–g) Cumulative distributions of antennal tip-to-head distance (e), angle relative to the body axis (f), and inter-antennal tip spacing (g) across curvature conditions. Colors are as in (d).

**Figure S11.**
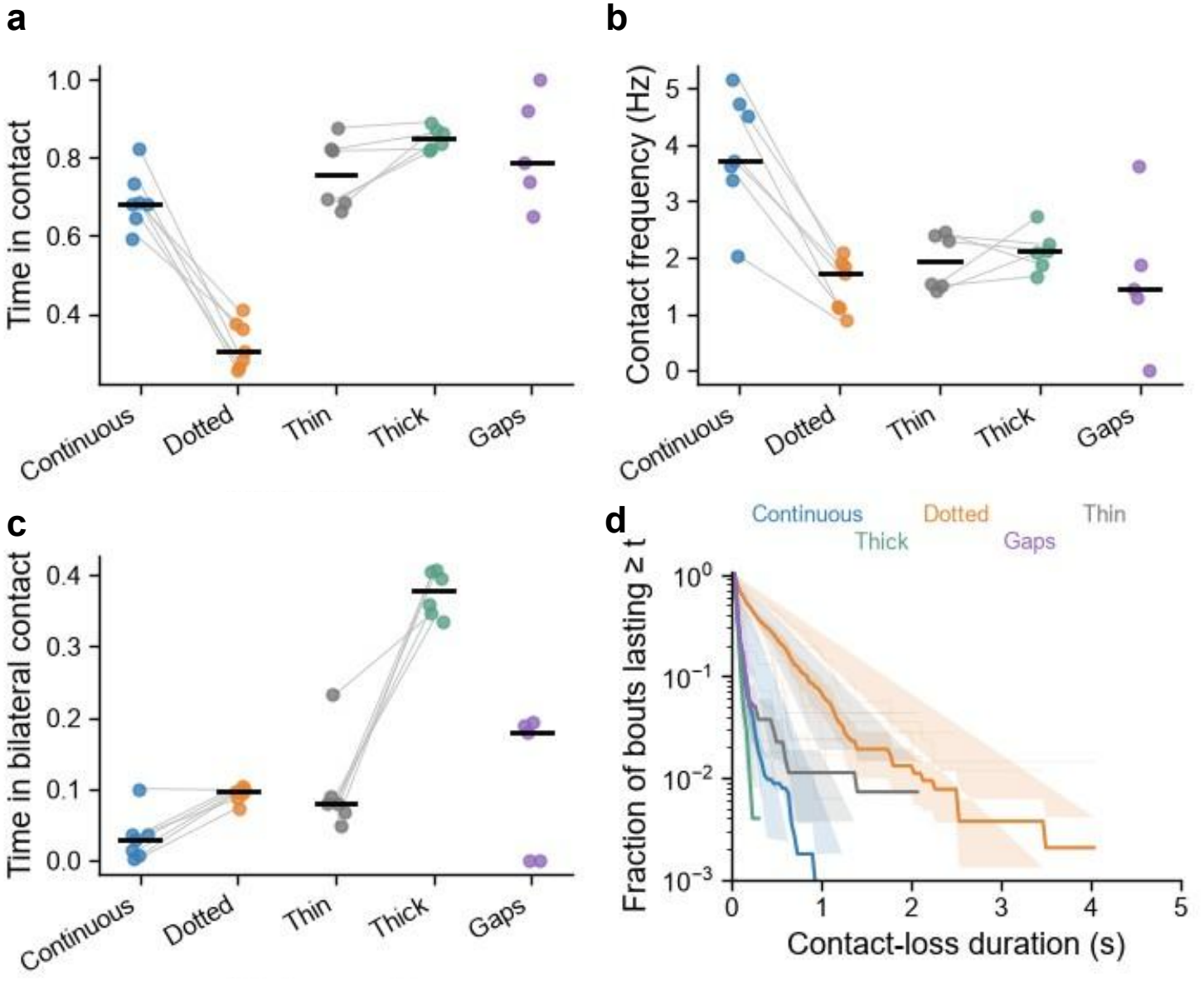
Temporal and bilateral statistics of antennal contact across trail geometries. (a) Fraction of time during which at least one antenna contacted the trail. (b) Frequency of antennal contact, quantified from transitions from non-contact to contact. (c) Fraction of time during which both antennae simultaneously contacted the trail. Points in (a-c) represent individual recordings, gray lines connect paired measurements, and horizontal black lines indicate medians across recordings. (d) Complementary cumulative distributions of the duration of interruptions in antennal contact. Only interruptions for which both the onset and termination were observed were included. Thick lines indicate the mean across recordings and shading indicates SEM.

**Figure S12.**
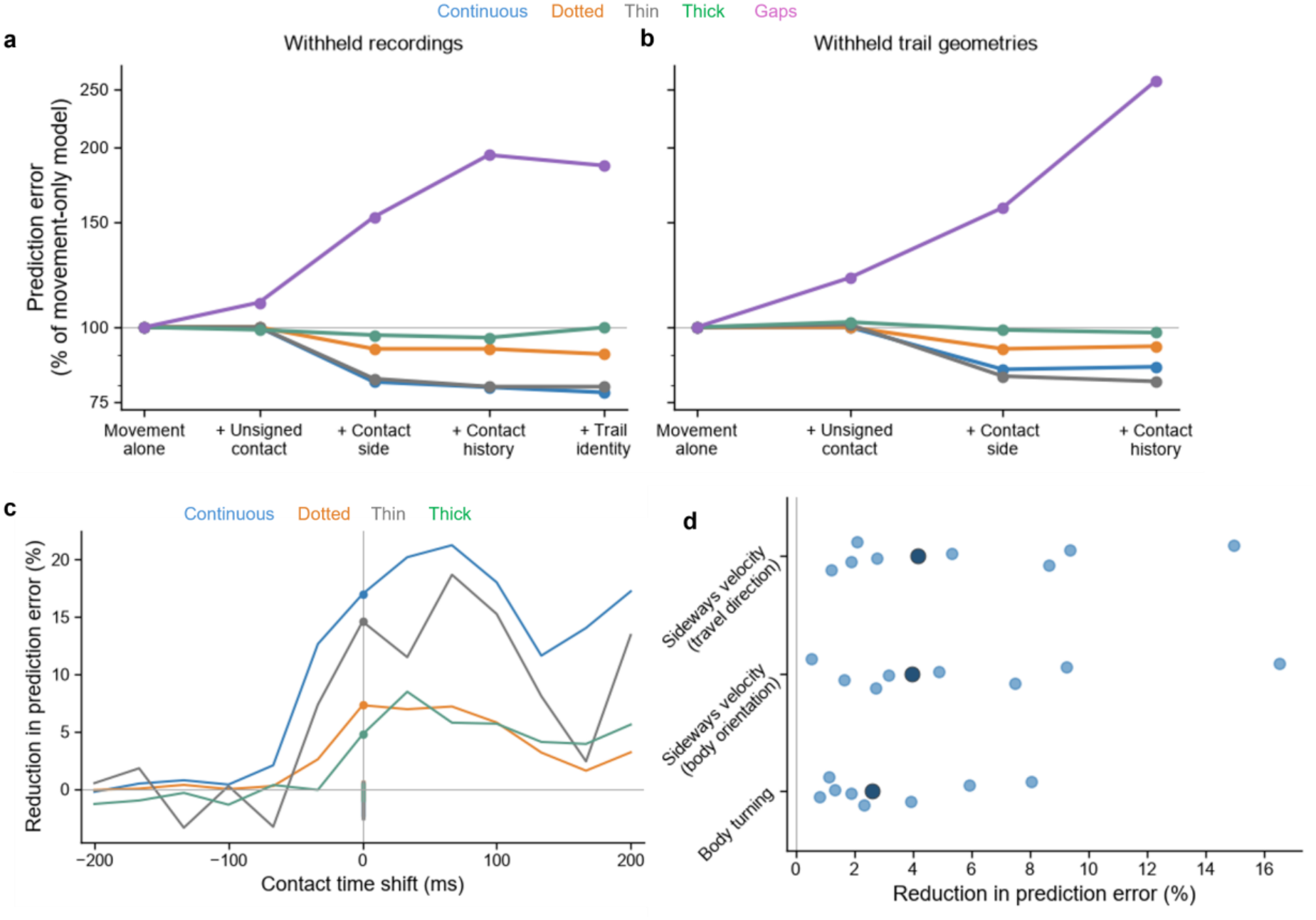
Contributions of sensory information to directional movement prediction. (a,b) Prediction error (% of movement-only model) upon sequentially adding unsigned contact, contact side, contact history, and trail identity for withheld recordings (a) and withheld trail geometries (b; trail identity omitted). (c) Reduction in prediction error from contact side as a function of contact time shift (positive shifts use future contact relative to movement); vertical bars at zero shift mark central 95% intervals from circularly shifted contact signals. (d) Reduction in prediction error from contact side when predicting sideways velocity relative to preceding travel direction, sideways velocity relative to body orientation, and body turning. Light blue circles, individual recordings; dark circles, aggregate estimates.

**Figure S13.**
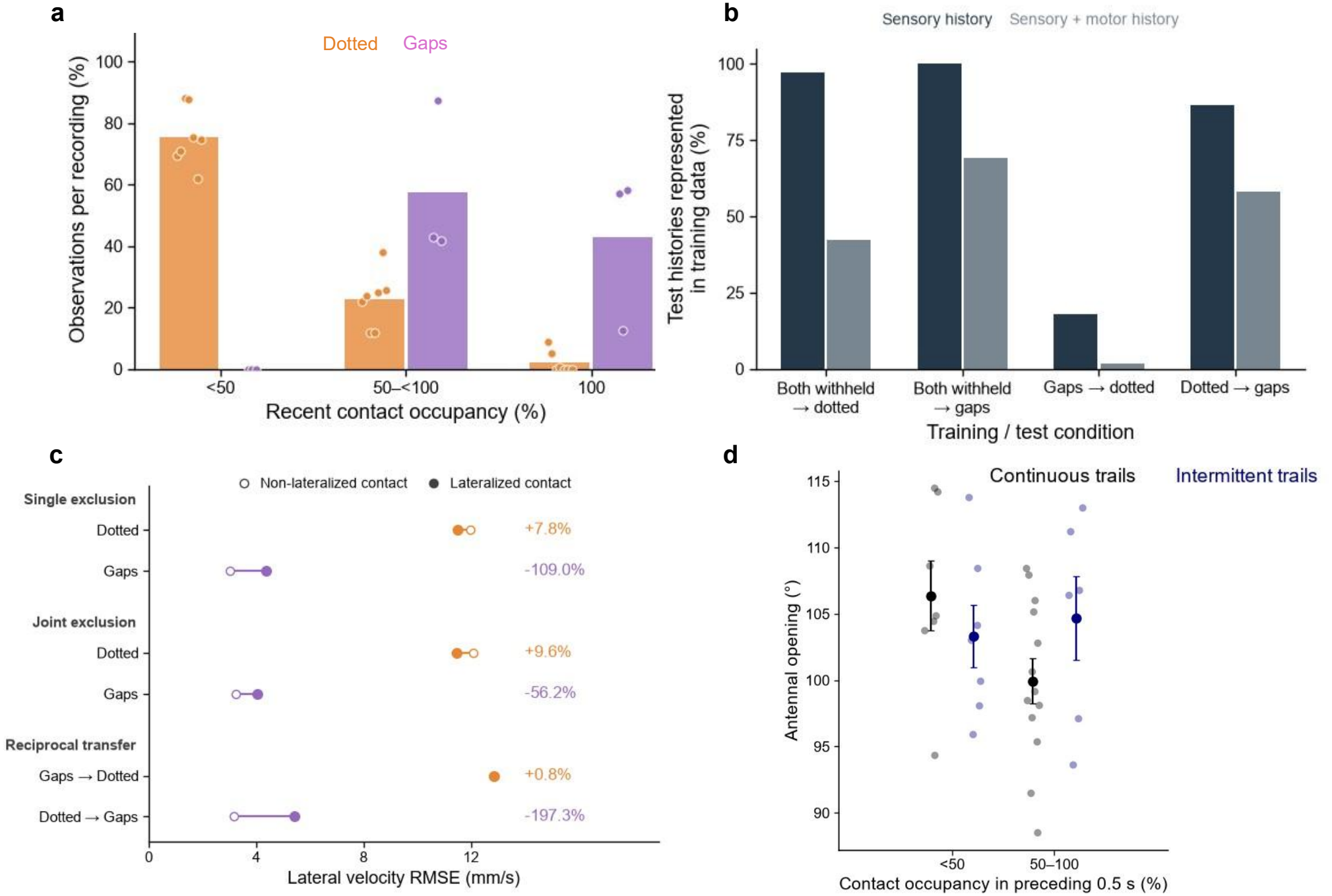
Sensory history, antennal opening, and prediction generalization across trails. (a) Percentage of eligible observations per recording across recent contact occupancy bins on dotted and gapped trails (bars, means across recordings; points, individual recordings). (b) Percentage of test observations represented in training data within specified sensory or joint sensory and motor history tolerances across exclusion and transfer conditions. (c) Lateral velocity RMSE without (open circles) and with (filled circles) lateralized contact following single-geometry exclusion, joint exclusion, and reciprocal transfer between dotted and gapped trails; right-hand values indicate the corresponding percentage reduction in MSE. (d) Antennal opening following unilateral contact across 0.5-s contact occupancy bins on continuous and intermittent trails (small points, recording means; large circles and error bars, mean ± SEM across recordings; within-group Holm-adjusted Wilcoxon tests, *P* ≥ 0.23).

